# Metal-dependent oligomerization of the IF1 coiled-coil suggests a mechanism for regulating mitochondrial ATP synthase inhibition

**DOI:** 10.64898/2026.12.04.771406

**Authors:** Julia Jerolamon, Kapil P. Joshi, Andrei T. Alexandrescu, Nathan N. Alder

**Affiliations:** Department of Molecular and Cell Biology, University of Connecticut, 91 N. Eagleville Road, Storrs, CT 06269-3125, USA

**Keywords:** IF1, ATP synthase, complex V, mitochondria, transition metals, coiled-coil, oligomerization, nuclear magnetic resonance (NMR), protein stability, metal ion-protein interaction

## Abstract

ATPase inhibitory factor 1 (IF1) is a protein that inhibits the ATP hydrolysis activity of the mitochondrial F₁F_O_-ATP synthase under conditions of bioenergetic stress. The coiled-coil IF1 protein is inhibitory as a dimer and non-inhibitory as a tetramer. The oligomeric state of IF1 is known to be modulated by pH, but it remains to be established if other factors affect IF1 function. In this study, we investigated whether transition metal binding affects IF1 stability and oligomerization. We found that binding of divalent transition metal ions increased IF1 thermal stability in a manner generally consistent with the Irving-Williams series, with Zn^2+^ and Cu^2+^ showing the strongest effects. Chemical crosslinking and solution NMR experiments showed that both metals promote the non-inhibitory tetrameric state of IF1. Site-directed mutagenesis identified the histidine residues involved in stabilization that likely constitute the Zn^2+^ and Cu^2+^ binding sites. Solution NMR revealed that metal binding is reversible and involves oligomerization of the structured coiled-coil region of IF1, while the N-terminus remains disordered. We determined low µM apparent dissociation constants for Zn^2+^ and Cu^2+^, indicating that metal ion stabilization of the IF1 tetramer could be a factor under physiological conditions, but is more likely potentiated at higher matrix metal ion concentrations under pathogenic states. Taken together, these findings support a model in which mitochondrial metal homeostasis could influence cellular energy metabolism *via* metal-dependent control of IF1 oligomerization and thereby its regulation of ATP synthase activity.

## Introduction

The inhibitory protein IF1 is an endogenous regulator of the mitochondrial F₁F_O_-ATP synthase (1). ATP synthase is the main driver of ATP production during steady-state oxidative phosphorylation; however, under severe bioenergetic stress, as occurs with hypoxia, ATP synthase can operate in reverse as an ATP hydrolysis-driven proton pump to maintain or restore the mitochondrial inner membrane potential (2). Cells rely on the inhibitor IF1, which is activated by the drop in matrix pH during mitochondrial stress, to inhibit ATP hydrolysis by ATP synthase. The inhibitory activity of IF1 preserves ATP energy stores and permits controlled depolarization of mitochondria (1). Additionally, IF1 reinforces cristae curvature by stabilizing ATP synthase oligomers at the cristae rims (3, 4) and has been proposed to inhibit the opening of the permeability transition pore (mPTP) (5). Together, the roles of IF1 in preserving ATP stores, permitting controlled mitochondrial depolarization, stabilizing cristae architecture, and limiting mPTP-associated apoptosis make the ATP synthase inhibitor an important contributor to cell survival, particularly under oxygen-limited conditions (6).

The IF1 monomer is intrinsically disordered and becomes structured through its assembly into coiled-coil homodimers and homotetramers (7–10). The dimer is the inhibitory form of the protein, in which the C-terminal halves of two monomers form an antiparallel coiled-coil (Figure S1A), leaving the unfolded N-termini solvent-exposed and free to bind and inhibit ATP synthase (7). The IF1 tetramer is formed as a dimer of dimers that is thought to occlude the ATP synthase-binding N-termini, rendering this oligomeric state a non-inhibitory species (10). The IF1 tetramer is dominant in healthy mitochondria where ATP synthase is uninhibited. However, acidification of the matrix that occurs with mitochondrial dysfunction promotes dissociation of tetramers into the inhibitory dimers, providing a mechanism to inhibit ATP synthase (8, 11). Along the dimeric coiled-coil interface, there is a group of conserved histidine residues (H49, H56, and H70) (Figure S1B (12)) with apparent *pK*_a_ values of 6.2-6.8, whose protonation has been proposed to tune pH responsiveness (7); specifically, it is proposed that the protonation of these His residues destabilizes the tetramer by electrostatic repulsion. Consistent with this, the H49K mutant of IF1 is rendered pH-insensitive and constitutively dimeric (13). Accordingly, the oligomeric distribution of IF1 favors the tetramer at pH above 6.7, and favors the dimer at acidic pH (8).

In addition to pH, main-group cations were shown to modulate oligomerization in recombinant bovine IF1-Y33W, where Ca²⁺ and Na⁺ destabilized oligomers at high millimolar concentrations (63-250 mM) (9). In the 1980s and 1990s, several studies showed that Zn^2+^ and Cd^2+^ reduced ATPase inhibition by IF1. Because these observations were made before the IF1 structure and oligomeric organization were defined, it remained an open question whether the effects of the transition metals originated from metal binding to the IF1-ATP synthase binding site, or binding to IF1 directly (13–17). Subsequent studies focused on the pH-dependent oligomerization, protein structure, and cellular functions, whereas the relationship between metal ions and IF1 remained largely unexplored.

Metal dyshomeostasis has been implicated in diseases characterized by mitochondrial dysfunction, including cancer (18, 19), cardiovascular disease (20–22), and neurological disease (23–25). During ischemic or oxidative stress, intracellular zinc levels increase and accumulate in mitochondria through cation uptake pathways favored by the negative matrix potential (25). Zinc accumulation in mitochondria generally activates apoptotic signaling through loss of membrane potential, ATP depletion, mPTP opening, and mitochondrial fragmentation (21, 25–27). In cuproptosis, a recently described form of copper-dependent cell death, copper accumulation in mitochondria disrupts lipoylated TCA-cycle proteins and induces proteotoxic stress (28). These observations suggest that changes in mitochondrial metal availability during disease states could influence mitochondrial stress regulators such as IF1. Under normal physiological conditions, metallation of IF1 through labile pools of low-molecular-mass (LMM) metal complexes (29) could also play a regulatory role, working alongside pH to modulate IF1 oligomerization.

Several aspects of IF1 regulation remain undefined and/or contradictory. There is a discrepancy in the field regarding whether IF1 inhibits only ATP hydrolysis or can also inhibit ATP synthesis, and if IF1 contributes to the increased glycolysis described by the Warburg effect in cancer (1, 30–33). Also debated is whether the enzymatic phosphorylation of an N-terminal serine in IF1 renders the inhibitor unable to bind ATP synthase (30, 32). The differing findings in these topics suggest that IF1’s inhibitory ability is likely to be shaped by unknown variables beyond pH within the experimental model, cell type, and physiological context. In this study, we investigated whether stress-relevant transition metals could contribute to IF1’s conformational stability and oligomeric organization. We hypothesized that the same histidine residues that constitute the pH-sensitive switch may also regulate IF1 oligomerization through metal coordination. We used circular dichroism, crosslinking, and ^1^H-^15^N NMR spectroscopy to show that Zn²⁺ and Cu²⁺ at low-micromolar concentrations shift human IF1 toward the tetrameric, non-inhibitory state. The main contributors to metal coordination were identified as H48, H56, and H70 within the structured coiled-coil domain of IF1. These findings suggest an additional factor in the regulation of IF1 and how it modulates ATP synthase activity.

## Results

### Transition metals increase the thermal stability of IF1

Previous studies have shown that Zn^2+^ and Cd^2+^ can modulate the inhibitory action of IF1 on ATP synthase (13–17); however, whether these metals bind directly to IF1 has remained an open question. The possibility of IF1 metal coordination is supported by the number of conserved histidine and glutamate residues in the coiled-coil region, both of which can serve as ligands for metals (34). As an initial screen, we assessed IF1 thermal stability against a panel of divalent metal ions using circular dichroism (CD)-monitored thermal denaturation at 222 nm. IF1 thermal unfolding was monitored at pH 6.8, where both dimeric and tetrameric forms of IF1 coexist, in the absence or presence of 40 µM Zn²⁺, Cu²⁺, Ni²⁺, Co²⁺, Fe²⁺, Mn²⁺, Cd²⁺, Mg²⁺, or Ca²⁺. The metal ion concentrations (40 µM) were at an 8-fold molar excess compared to IF1_monomer_. The resulting melting profiles in the presence of metals were compared to the metal-free apo control (Figure 1A).

**Figure 1.**
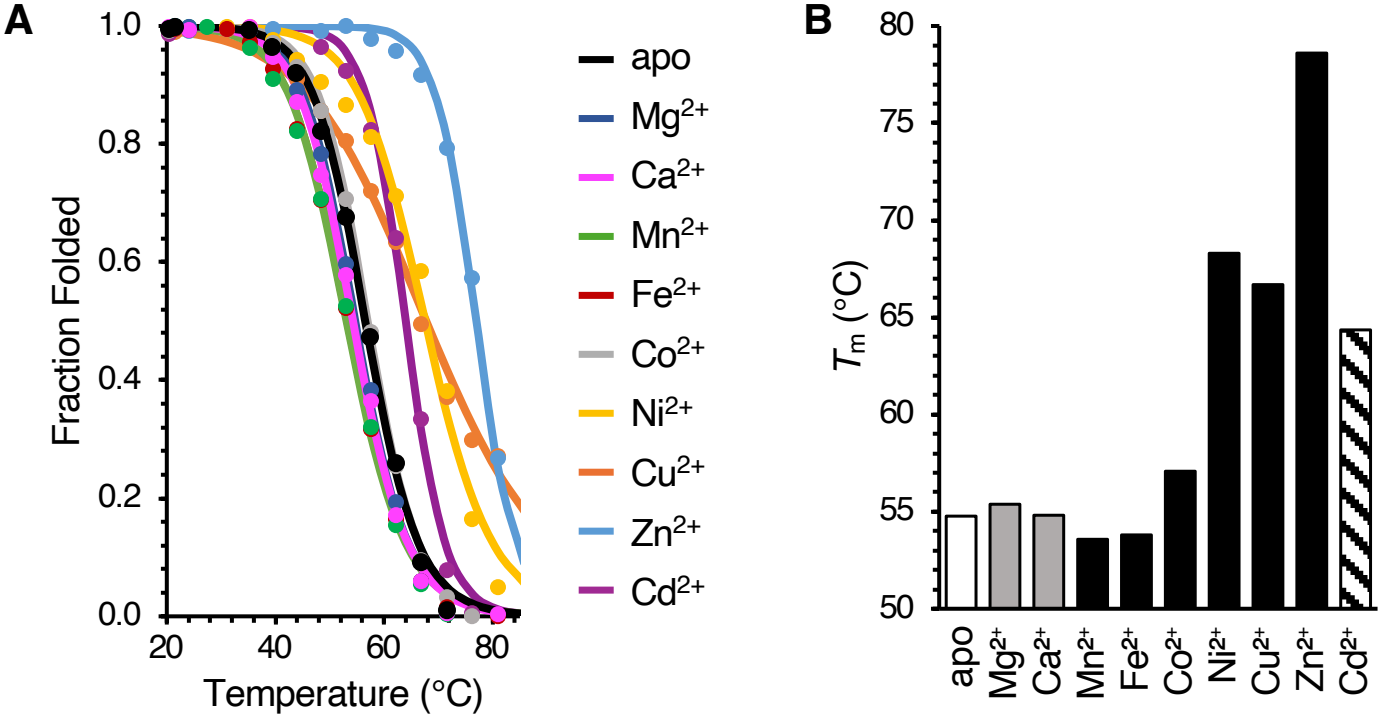
Transition metals increase the thermal stability of IF1. **(A)** Divalent metal screen against IF1 monitored by CD thermal denaturation. The experiments were performed in 10 mM MOPS, pH 6.8, containing 50 mM NaCl. The concentration of IF1monomer was 5 µM, and the metal concentration across the screen was 40 µM. **(B)** The melting temperature (*T*_m_) for each metal condition was calculated using Eq. 2. Bars are shaded according to metal classification: apo IF1 is shown in white, Mg²⁺ and Ca²⁺ are shown in gray as non-transition metals, the first-row transition metals are shown in black, and Cd²⁺ is shown with striping as a second-row transition metal.

The melting temperature (*T*_m_) of apo IF1 around neutral pH is ∼55°C, consistent with previously reported values (9). The alkaline earth metals Mg²⁺ and Ca²⁺ did not increase stability relative to apo IF1 at the tested concentration. The d-block transition metal ions showed stabilization that roughly increases with their atomic number in the first row of the periodic table: Mn²⁺ < Fe^2+^ < Co²⁺ < Ni²⁺ < Cu²⁺< Zn²⁺ (black bars in Figure 1B). This order is similar to the Irving-Williams series (35), which empirically describes the stability of first-row transition metal complexes. The only second-row transition metal we tested was Cd^2+^, which is chemically similar to Zn^2+^, and shows a stabilization of IF1 similar to Cu^2+^ and Ni^2+^.

According to Hard-Soft Acid-Base (HSAB) principles (36), hard metals (preferring ionic bonds) tend to be coordinated by hard electronegative oxygen-containing amino acids such as Glu or Asp, whereas borderline or soft metals (preferring covalent bonds) tend to be coordinated by Cys and/or His residues (37, 38). Because the largest effects on IF1 thermal stability were observed with the borderline/soft metals including Zn^2+^, Cd^2+^, Cu^2+^, and Ni^2+^ (Figure 1B), the observation suggests Cys or His are involved in metal coordination. The IF1 sequence contains no Cys residues. However, it does contain five conserved His residues, three of which occupy an unusual heptad **d** position in the interior of the antiparallel coiled-coil that is usually occupied by nonpolar residues (Figure S1) (7). The subsequent experiments focused on Cu²⁺ and Zn²⁺ because they produced strong stabilization in the initial screen and are more physiologically relevant than the other stabilizing ions identified.

### Zinc and copper differentially stabilize IF1 dimers and tetramers

We examined the effects of Zn²⁺ and Cu²⁺ on IF1 thermal stability at pH values that favor discrete IF1 oligomeric states. Experiments were performed with 5 µM IF1_monomer_ at pH 5.3 in 10 mM MES buffer, where IF1 is mostly dimeric, and at pH 6.8 and 7.9 in 10 mM MOPS buffer, where the tetramer population increases with pH relative to the dimer (8, 9). This pH-oligomer relationship previously reported in the literature was also demonstrated in our crosslinking experiments using disuccinimidyl sulfoxide (DSSO) (Figure S2). The ionic strength was maintained across the titrations at the same level as that for the apo sample containing 50 mM NaCl. The resting baseline matrix pH in mammalian cell models is between ∼7.6-7.98 (39–41). In extreme cases like ischemic acidosis, the matrix pH drops into the 6.2 to 6.8 range (39, 42). By comparison, the ‘acidic’ condition in this study is pH 5.3, which is far below the lowest threshold for the matrix. This pH was required for near-complete ionization of the histidine side chains that constitute the ‘switch’ for pH-dependent oligomerization, helping ensure a mostly dimeric population without interference from higher-order oligomers. Other published works that have studied IF1 at pH ∼5.3 (8, 9, 43), and our CD, NMR, and crosslinking data showed that IF1 remains folded and dimeric at this pH.

CD spectroscopy was used to measure IF1 thermal stability by monitoring protein ellipticity at 222 nm across titrations with ZnCl_2_ (Figure 2A) and CuCl_2_ (Figure 2B). Figure S3 shows representative far-UV CD spectra for apo, and metal-bound IF1 thermal denaturation, and Figure S4 demonstrates that the unfolding transition at pH 6.8 with and without 10 µM metal is reversible after cooling. The unfolding curves in Figures 2A and 2B were fit using a two-state thermal unfolding model to estimate the apparent *T*_m_ and van Hoff enthalpy values (Δ*H_vH_*_,app_). Figure 2C summarizes the Δ*T*ₘ (*T*_m,metal_ – *T*_m,apo_) values as a function of metal concentration for titrations that produced a concentration-dependent increase in thermal stability. These were fit to Eq. 6 to estimate apparent dissociation constants (*K*_d,app_) from the thermal shift responses (44), summarized in Table 1. Figure S5 shows the changes in Δ*H_vH_*_,app_, reflecting the rate of protein unfolding scaling with cooperativity and enthalpic stabilization. We note that rigorous measurements of *T*_m_ and Δ*H_vH_* are confounded by the multi-oligomeric nature of this system and would require measurements of multiple IF1 concentrations; therefore, these *T*_m_ and Δ*H_vH_*_,app_ values should be taken as apparent descriptors of unfolding rather than true thermodynamic unfolding parameters. We also note that in some cases, added metals stabilized IF1 such that full unfolding profiles could not be obtained within our experimental temperature range. For these curves, fits were made using an unfolded baseline that was constrained to the corresponding IF1 sample without metals added (see Experimental Procedures). The parameters obtained from these fits are therefore dependent on the assumed unfolding baseline and should be considered apparent values for comparative analysis. With those caveats, we observed several key differences in the effects of Zn^2+^ vs. Cu^2+^ on IF1 thermal unfolding.

**Figure 2.**
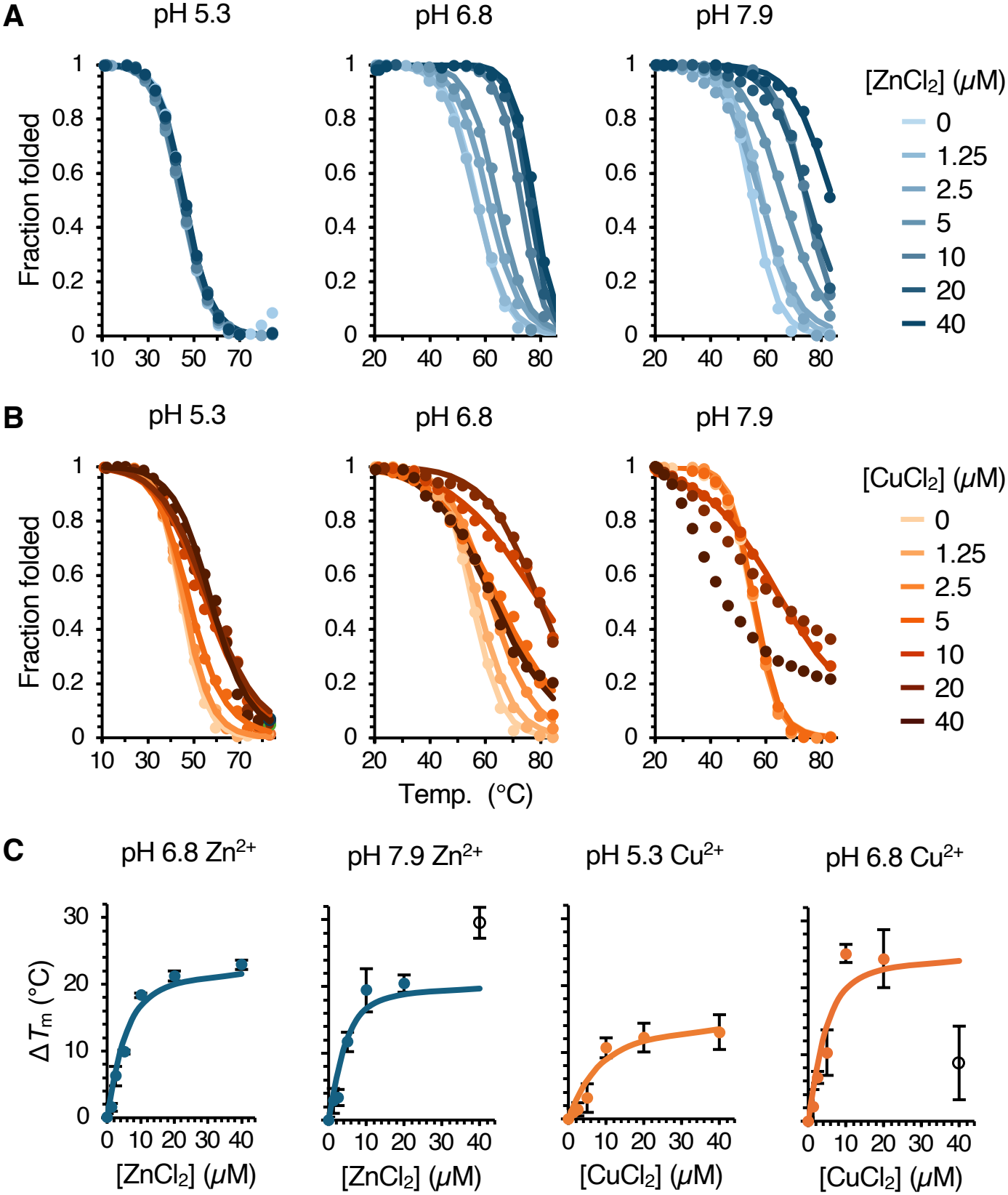
Zn²⁺ and Cu²⁺ have distinct pH-dependent effects on IF1 stability. Thermal unfolding of IF1 was assessed at pH 5.3, 6.8, and 7.9, corresponding to dimeric IF1, mixed oligomeric species, or IF1 tetramers, respectively. The experiments were performed with 5 µM IF1, in 10 mM MES buffer for pH 5.3, or 10 mM MOPS for pH 6.8 and 7.9. The ionic strength was maintained at 50 mM across titrations. **(A)** Thermal denaturation curves across a ZnCl_2_ titration at pH 5.3, 6.8, and 7.9. **(B)** Titration series of CuCl_2_ presented as in (A). Individual points represent the average value of 3 technical replicates, and the lines represent fitted curves to Eq. 3 used to estimate *T*_m_. **(C)** Δ*T*ₘ values, calculated as (*T*_m,metal_ – *T*_m,apo_), as a function of metal concentration were fitted to Eq. 6. The open circle in the pH 7.9 Zn^2+^ plot indicates that this data point was excluded from the fitting analysis as it fell outside the primary stabilization transition. The open circle in the pH 6.8 Cu^2+^ plot was also excluded from the fitting analysis due to irreversible unfolding behavior. Error bars represent the mean ± SD from independent replicates (n=3).

**Table 1.** Apparent thermodynamic parameters for Zn²⁺- and Cu²⁺-dependent IF1 stabilization ^a^.

| **Metal** | **pH** | **Δ*T*<sub>m, max</sub> (°C)<sup>b</sup>** | ***K*<sub>d,app</sub> (µM)** |
|---|---|---|---|
| Zn<sup>2+</sup> | 5.3 | neg. <sup>c</sup> | ND<sup>d</sup> |
| Zn<sup>2+</sup> | 6.8 | 25 ± 3 | 3.1 ± 1 |
| Zn<sup>2+</sup> | 7.9 | 21 ± 0.4 | 1.8 ± 1 |
| Cu<sup>2+</sup> | 5.3 | 15 ± 0.6 | 5.8 ± 1 |
| Cu<sup>2+</sup> | 6.8 | 26 ± 2 | 1.9 ± 0.5 |
| Cu<sup>2+</sup> | 7.9 | ND<sup>e</sup> | ND<sup>e</sup> |

<sup>a</sup> Fits from Figure 2C were used to determine the *K*<sub>d,app</sub> for metal binding to IF1 using Eq. 4. Values are mean ± SD from three independent replicates.
<sup>b</sup> Δ*T*<sub>m,max</sub> is the maximal Δ*T*<sub>m</sub>, representing the upper asymptote in curve fitting to Eq. 4.
<sup>c</sup> Negligible effect on thermal stability.
<sup>d</sup> The *K*<sub>d,app</sub> from thermal stabilization was not determined. <sup>1</sup>H<sup>-15</sup>N NMR-determined *K*<sub>d,app</sub> for metal binding at pH 5.3 was 17 ± 12µM.
<sup>e</sup> Cu<sup>2+</sup> at pH 7.9 was not fitted due to irreversible unfolding.

Zn^2+^ had no measurable effect on IF1 thermal stability at pH 5.3, but robustly increased stability at near-neutral and alkaline pH values (Figure 2A,C; Figure S3). When starting from a mixed population of dimers and tetramers (pH 6.8) or mostly tetramers (pH 7.9), Zn^2+^ caused a marked increase in *T*_m_, rising steeply up to 2-molar equivalents of metal relative to IF1 and saturating at 78 ± 1°C and 85 ± 2°C, respectively. Based on these response profiles, Zn^2+^ saturably increased the IF1 *T*_m_ with low micromolar affinity, yielding *K*_d,app_ values of 3.1 ± 1 µM and 1.8 ± 1 µM at pH 6.8 and 7.9, respectively (Table 1). Furthermore, Zn^2+^ caused pH-dependent effects on the calculated Δ*H_vH_*_,app_ values (Figure S5). At near-neutral pH, Δ*H_vH_*_,app_ showed a saturable increase with Zn^2+^ that closely tracked the *T*_m_ response, suggesting that Zn^2+^ caused both enhanced thermal stability and greater unfolding cooperativity. In contrast, at alkaline pH, where IF1 is essentially all tetrameric, the Δ*H_vH_*_,app_ values did not systematically increase with Zn^2+^, suggesting that the Δ*H_vH_*_,app_ increase observed at pH 6.8 is related to changing the IF1 oligomeric state.

Cu^2+^ elicited a markedly different IF1 thermal unfolding response (Figure 2B,C; Figure S3). When starting from mostly dimers (pH 5.3) or mixed dimers and tetramers (pH 6.8), Cu^2+^ stabilized IF1, causing a dose-dependent increase in *T*_m_. This increase was modest under acidic conditions (saturating at 58 ± 3°C with a *K*_d,app_ of 5.8 ± 1 µM) and stronger near neutral pH (saturating at 80 ± 1°C with a *K*_d,app_ of 1.9 ± 0.5 µM) (Table 1). Interestingly, although Cu^2+^ enhanced thermal stability, the calculated Δ*H_vH_*_,app_ values for titration of this ion under both pH conditions decreased up to equimolar Cu^2+^:IF1 concentrations and stabilized thereafter (Figure S5), suggesting a loss of cooperativity and/or a greater number of populating intermediates on the unfolding pathway. An unusual trend was observed with Cu^2+^ titration under alkaline conditions, where the *T*_m_ remained unchanged up to equimolar Cu^2+^:IF1, but then showed broader, incomplete unfolding curves (Figure 2B, pH 7.9). This thermally resistant population of IF1 indicated that copper overload at alkaline pH may lead to irreversible misfolding and/or protein aggregation, which was supported by refolding experiments in which the IF1 samples did not regain their native secondary structure after cooling (Figure S6). Because the thermal melting curves for IF1 with Cu^2+^ titration at alkaline pH were not well described by the two-state model, we did not calculate *T*_m_ or Δ*H_vH_*_,app_ values for this dataset.

Together, these results show that Zn^2+^ and Cu^2+^ have different effects on IF1 thermal stability over the tested pH regimes. Zn^2+^ preferentially stabilizes IF1 in the neutral-to-alkaline pH range where the tetramer population is appreciable but has no effect on apparent stability under acidic conditions where IF1 is primarily dimeric. By contrast, Cu^2+^ stabilizes IF1 at acidic and neutral pH but promotes non-specific aggregation at excess metal concentrations at alkaline pH. Under acidic conditions, Cu^2+^ generally maintains protein interactions more strongly than Zn^2+^ does (45), consistent with our observed pH dependence profiles. Furthermore, our finding that Cu^2+^ causes IF1 destabilization or aggregation at alkaline pH and at high [Cu^2+^] is consistent with the known effect of spurious copper binding on protein aggregation and misfolding (46–48).

### Crosslinking reveals Zn²⁺ and Cu²⁺ both promote assembly of higher-order oligomers

Having established that DSSO crosslinking reports the expected pH-dependent changes in IF1 oligomeric state (Figure S2), we used this approach to determine whether Zn^2+^- and Cu^2+^-dependent thermal stabilization was accompanied by changes in IF1 oligomerization (Figure 3). As previously established, IF1 exists in equilibrium of dimers and tetramers at pH ∼6.8 (8, 9); therefore, this pH was used as the standard condition across both metal titrations, allowing detection of metal-induced oligomeric shifts in either direction. As expected, the crosslinked apo condition resolved by SDS-PAGE ran as a nearly even mixture of dimers and tetramers. Faint bands in the gel corresponding to trimeric and monomeric species are likely a result of crosslinking efficiency rather than a reflection of IF1’s oligomeric state, as previous biophysical and structural studies of mammalian IF1 identified the dimer and tetramer as the principal species (7–10). This crosslinking artifact is reflected in Figure S7, where the trimer and monomer bands in the crosslinking gels decrease with increasing crosslinker concentration.

**Figure 3.**
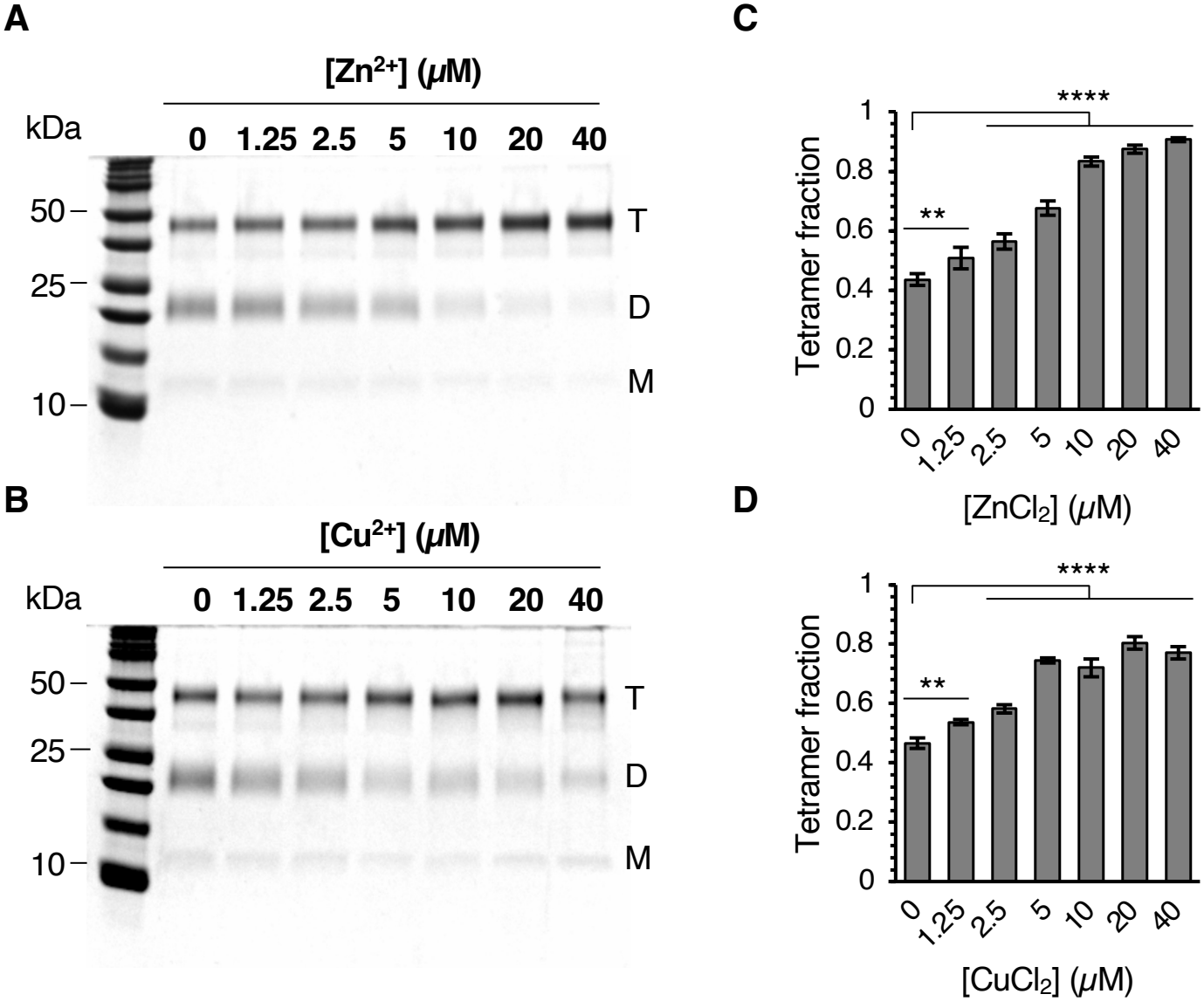
DSSO crosslinking reveals metal-dependent oligomerization of IF1. IF1 crosslinking reactions were incubated with Zn^2+^ or Cu^2+^ (0-40 µM) in 10 mM MOPS pH 6.8, containing 50 mM NaCl. The IF1_monomer_ concentration was 5 µM and the concentration of DSSO was 0.5 mM. **(A, B)** Representative Tris-Tricine SDS-PAGE images of the Zn^2+^ (A) and Cu^2+^ (B) titrations, with the oligomeric species indicated as T, D, and M for tetramer, dimer, and monomer, respectively. **(C, D)** Densitometric analysis of the Zn^2+^ (C) and Cu^2+^ (D) titrations, shown as the calculated tetramer fraction (tetramer/(dimer + tetramer)) as a function of metal concentration. Data are presented as mean ± SD (n=3). Statistical significance was assessed by one-way ANOVA followed by Dunnett’s multiple-comparisons test versus apo: \*\**p* < 0.01, \*\*\*\**p* < 0.0001.

Both Zn^2+^ and Cu^2+^ appeared to shift the oligomeric distribution, favoring the crosslinking of the tetrameric species (Figure 3). The progressive decrease in the dimeric bands and corresponding increase in the tetrameric bands across the metal titrations is consistent with a shift in equilibrium between dimer and tetramer states caused by metal binding. The magnitude of this effect was greater with zinc treatment than it was with copper. With Zn^2+^ treatment up to 40 µM, the fraction of tetramer relative to dimer increased from 0.45 in the apo reaction to nearly 0.9; whereas the tetrameric fraction for the Cu^2+^ experiments increased only to 0.8, plateauing at equimolar metal to protein concentration. While Zn^2+^ produced a progressive increase in crosslinked tetramer throughout the concentration range, Cu^2+^ increased tetramer formation at low to intermediate concentrations but deviated from this trend at the highest concentration tested. At 40 µM, the tetramer band intensity decreased, and some higher-order oligomer bands were faintly resolved. This matches the misfolding behavior observed at the highest Cu^2+^ concentration in the thermal denaturation experiments at pH 6.8 (Figures 2B, 2C).

### Conserved histidine residues contribute to metal-dependent stabilization of IF1

To identify the residues that contribute to metal-dependent IF1 stabilization, we performed a structure-guided alanine-substitution screen of His and Glu residues along the IF1 coiled-coil, as these are common ligands for metal coordination (37). The screen included five histidine substitutions, H48A, H49A, H55A, H56A, and H70A, and five glutamate substitutions, E52A, E59A, E61A, E66A, and E68A. These residues were selected based on their spatial distribution within the coiled-coil, with H48 and H55 in the **c** position, H49, H56, and H70 in the **d** position, and E52, E59, and E66 in the **g** position of the heptad repeat (Figure S1B) (12). E61 and E68 are in the **b** position of the heptad repeat and are part of a glutamate-rich environment. The sensitivity of each mutant to metal-induced thermal stability was investigated by CD-monitored thermal unfolding in the absence or presence of 10 µM ZnCl₂ or CuCl₂, in 10 mM MOPS, pH 6.8, containing 50 mM NaCl, and a total IF1_monomer_ concentration of 5 µM (Figure 4). In this screen, the lack of an alanine substitution effect on Δ*T*_m_ with added metals indicates that the site is not critical for metal-dependent stabilization.

**Figure 4.**
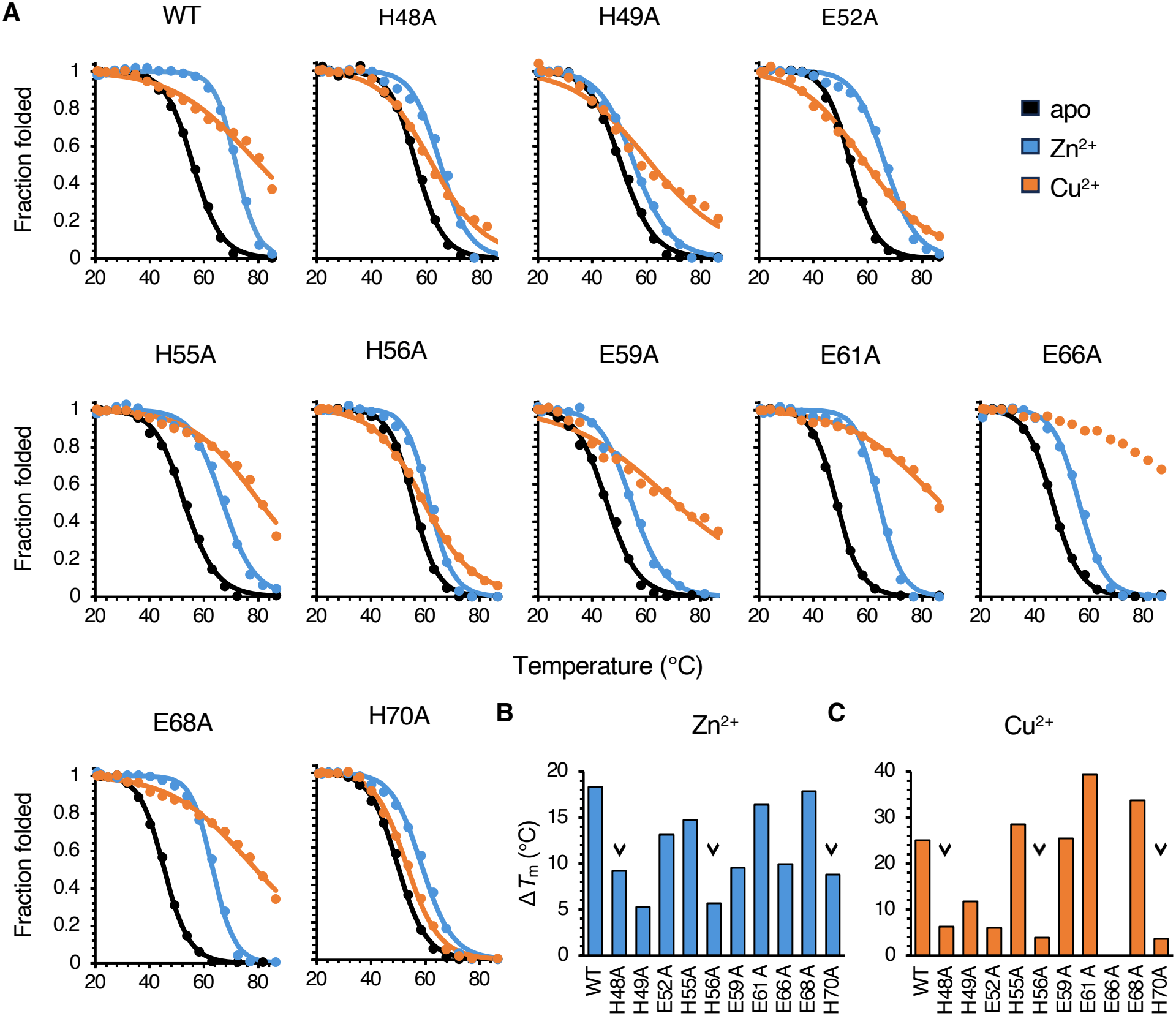
A mutational screen identifies residues that alter metal-dependent stabilization of IF1. **(A)** CD-monitored thermal unfolding curves for WT IF1 and the indicated alanine mutants in the absence or presence of 10 µM ZnCl₂ or CuCl₂ at pH 6.8. Individual points represent experimentally-derived fraction folded values and solid lines are fits to a two-state thermal unfolding model (Eq.3). **(B,C)** Metal-dependent thermal stabilization for Zn²⁺ (B) and Cu²⁺ (C), calculated as Δ*T*_m_ = *T*_m,metal_ - *T*_m,apo_ for each IF1 variant. Note that the y-axis scale differs between (B) and (C). The *T*_m_ for the E66A Cu²⁺ response was not determined, as the unfolding transition did not progress sufficiently within the experimental temperature range to reliably estimate a midpoint. Arrows indicate the His residues predicted to form the metal-binding site in AF3 models.

Table S1 reports the calculated *T*_m_ values derived from the unfolding transitions in Figure 4A. The apo *T*_m_ values across IF1 variants indicate that several residue substitutions measurably altered thermal stability. Specifically, the glutamate substitutions E59A, E61A, E66A, and E68A had *T*_m_ values in the 45-48 °C range, compared with 55 °C for WT IF1 at near-neutral pH. These values are closer to the *T*_m_ of WT IF1 at pH 5.3 (45 °C), suggesting that these glutamate-to-alanine substitutions could shift the oligomeric equilibrium toward the dimeric state; alternatively, these mutations could be destabilizing the coiled-coil without changing the dimer/tetramer distribution. The only glutamate substitution that did not notably impact thermal stability was E52A (*T*_m =_ 54°C). The thermal stability of the histidine substitutions H49A, H55A, and H70A was mildly lower than WT, with *T*_m_ values in the 50-54 °C range. The differences in thermal stability among IF1 variants highlight that this functional screen must be interpreted with caution, as the alanine substitutions may affect the stability of the oligomerization interface and, therefore, its ability to bind metal. However, in the case of E68A, where the apo *T*_m_ is approximately 10 °C lower than the WT, this IF1 variant was strongly stabilized by both Zn^2+^ and Cu^2+^. This demonstrates that even unstable forms of IF1 can still mediate metal coordination.

Among the histidine substitutions, H48A, H49A, H56A, and H70A reduced metal-dependent stabilization by 50% or more, whereas H55A retained a WT-like response. Several glutamate substitutions also exhibited lower metal sensitivity, suggesting they may, for example, participate as second-sphere coordinating residues. E59A and E66A experienced a lower Zn²⁺-induced stabilization than WT IF1, whereas these substitutions retained Cu²⁺ sensitivity. Moreover, Cu^2+^-treated E66A was substantially more thermally stable than WT, with the broad partial unfolding transition suggestive of aberrant folding or aggregation. In contrast, E52A was stabilized by Zn²⁺ but was markedly insensitive to Cu²⁺ treatment, suggesting that E52 contributes specifically to Cu^2+^-dependent stabilization. Overall, the His and Glu mutants suggest that there is a shared histidine-dependent core response to Zn^2+^ and Cu^2+^, superimposed on metal-specific contributions from surrounding Glu residues. This is consistent with the different thermal stabilization and crosslinking profiles observed in Figures 2 and 3, which collectively suggest that the two metals interact differently with IF1.

### NMR reveals reversible metal-dependent perturbation of the IF1 coiled-coil

To detect changes in the IF1 structure caused by metal binding, we collected a series of ^1^H-^15^N SOFAST-HMQC spectra of ^15^N-labeled IF1 as a function of increasing metal concentrations and used previously determined NMR assignments (BMRB 53396) to monitor changes in peak intensity (Figure 5) (49). The samples were at pH 5.3 in MES buffer containing 150 mM NaCl, under which conditions IF1 is mainly dimeric, and resonances in the NMR spectra from the structured coiled-coil region are well resolved.

**Figure 5.**
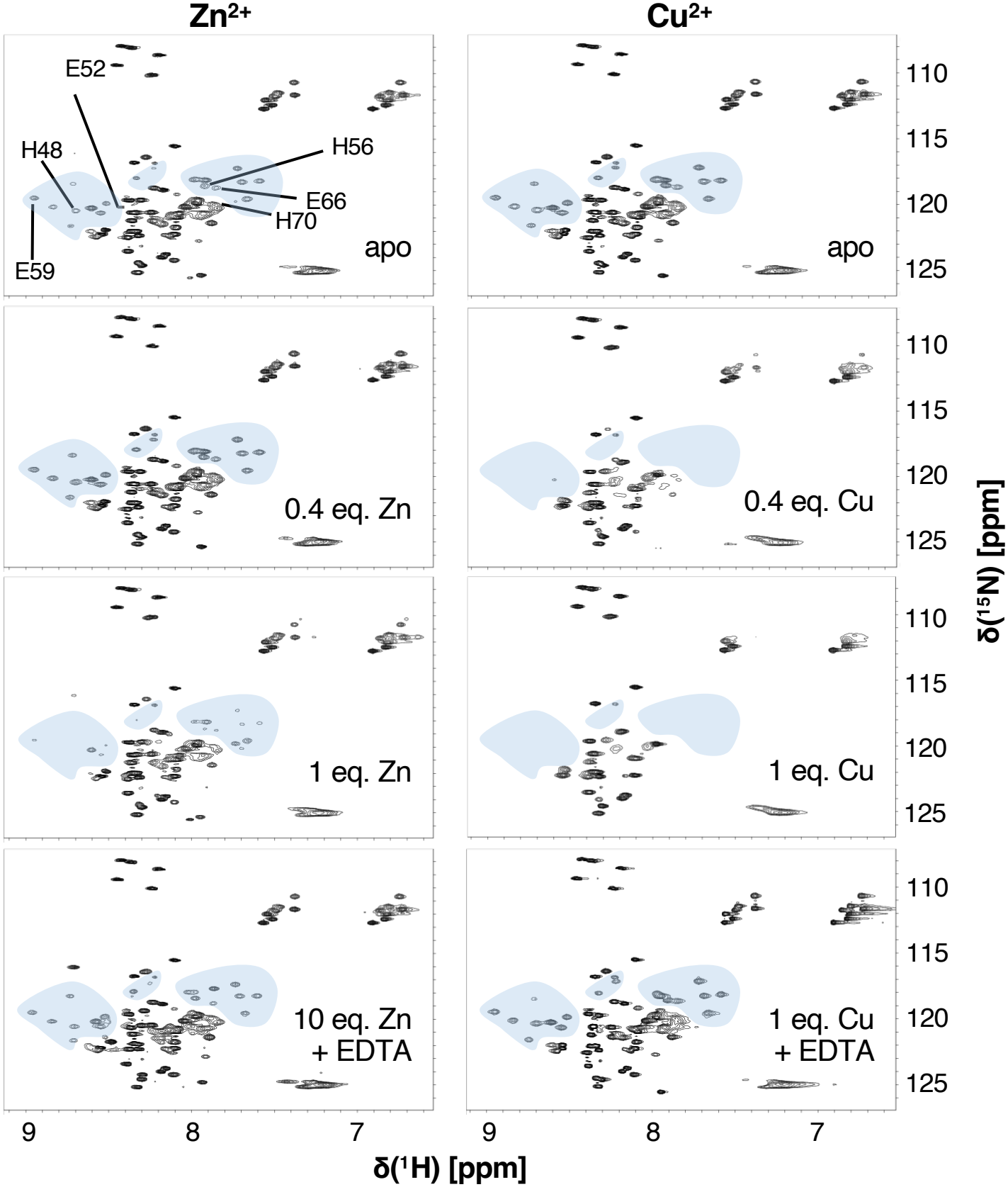
Metal-dependent attenuation of IF1 SOFAST-HMQC resonances and EDTA reversibility. ^1^H-^15^N SOFAST-HMQC spectra were collected for ^15^N-labeled IF1 in the absence or presence of ZnCl₂ or CuCl₂ in 10 mM MES pH 5.3, containing 150 mM NaCl. Selected spectra are shown for apo IF1, intermediate metal concentrations, and after addition of EDTA to metal-treated samples. Metal concentrations are indicated as molar equivalents relative to IF1_monomer_ (236 and 260 µM IF1 for the Zn^2+^ and Cu^2+^ titrations respectively). The residues identified by the mutational screen are labeled in the apo Zn²⁺ spectrum. Regions of the spectra highlighted in light blue correspond to resonances from the structured coiled-coil part of IF1. Peaks from these regions disappear with increasing metal concentrations while those from the unstructured N-terminus remain in the presence of metals. EDTA was added after the final point in each titration series, corresponding to 10 equivalents Zn²⁺ and 1 equivalent Cu²⁺. The Cu²⁺ titration was ended at 1 equivalent because resonances from the structured regions of the spectrum were broadened beyond detection at higher concentrations of the paramagnetic metal. Under both conditions, the attenuated resonances were restored by EDTA, indicating that the observed signal loss was metal-dependent and reversible.

In Figure 5, the blue-shaded regions in the NMR spectra correspond to peaks from the structured coiled-coil region of IF1, to highlight that these resonances were globally responsive to metal in a dose-dependent manner. By contrast, the peaks from the unfolded N-terminus were unchanged with increasing metal. Importantly, the metal-induced signal attenuation was reversible by EDTA. The residues involved in metal binding identified by the mutagenic screen are labeled in the apo spectrum of the Zn^2+^ sequence. H49 was not labeled because its resonance overlapped in a crowded region of the spectrum. The effects of Cu^2+^ on resonance attenuation were much more pronounced than those of Zn^2+^, with most of the structured peaks disappearing at substoichiometric concentrations. In contrast to diamagnetic Zn^2+^, Cu^2+^ is a paramagnetic metal and NMR signal attenuation at lower metal:protein molar ratios is due to paramagnetic relaxation enhancement. While NMR spectra of IF1 could be followed from 0.1 to 10-fold molar equivalents of Zn^2+^ to IF1_monomer_, we failed to detect peaks beyond a 1 molar equivalent of paramagnetic Cu^2+^.

In agreement with previous studies showing that alkaline pH increases the tetrameric population (8, 9), SOFAST-HMQC spectra collected across a pH titration showed progressive attenuation of resonances from the coiled-coil (peaks in regions shaded in blue) as pH was increased (Figure S8). The loss of structured resonances is consistent with a change in oligomerization state from dimer at low pH to tetramer at high pH, resulting in the loss of resonances from the structured coiled-coil region of IF1. Above pH 7.5, crosspeaks are lost from both the structured coiled-coil and the unstructured N-terminus, probably due to fast hydrogen exchange with increasing pH in the unfolded segment (50). These results broadly support that the spectral changes in response to metal treatment closely resemble those associated with conditions that alter the IF1 oligomeric ensemble, as shown in the pH titration (Figure S8). While dimers are expected to be the predominant species at pH 5.3 and there was negligible Zn^2+^-induced thermal stabilization in the CD experiments, the high protein concentration used in the NMR experiments (∼250 µM) combined with the presence of metals could facilitate tetramer formation. This, along with the crosslinking evidence, supports a model in which Zn^2+^ and Cu^2+^ promote the formation of higher-order oligomers.

At substoichiometric metal concentrations, we saw some enhanced selective broadening of the histidine and glutamate resonances implicated in metal binding by mutagenesis. However, the results were complicated by peak loss due to increased oligomerization state, exchange NMR broadening typical of µM dissociation constants, as well as paramagnetic broadening in the case of Cu^2+^. Due to the nonspecific broadening of structured resonances upon metal treatment, we could not use this dataset as a map of metal-coordinating residues. In Figures 6A and S9, we show the NMR peak intensities normalized to apo (*I/I_0_)* across the Zn^2+^ and Cu^2+^ titrations, respectively, for H48, H56, H70, E52, E59, and E66. All of these residues showed a similar response, except for E52 in the Zn^2+^ titration. This agrees with the finding reported in the mutational screen, where E52 did not appear to be involved in Zn^2+^ coordination, but strongly contributed to Cu^2+^-induced thermal stability.

**Figure 6.**
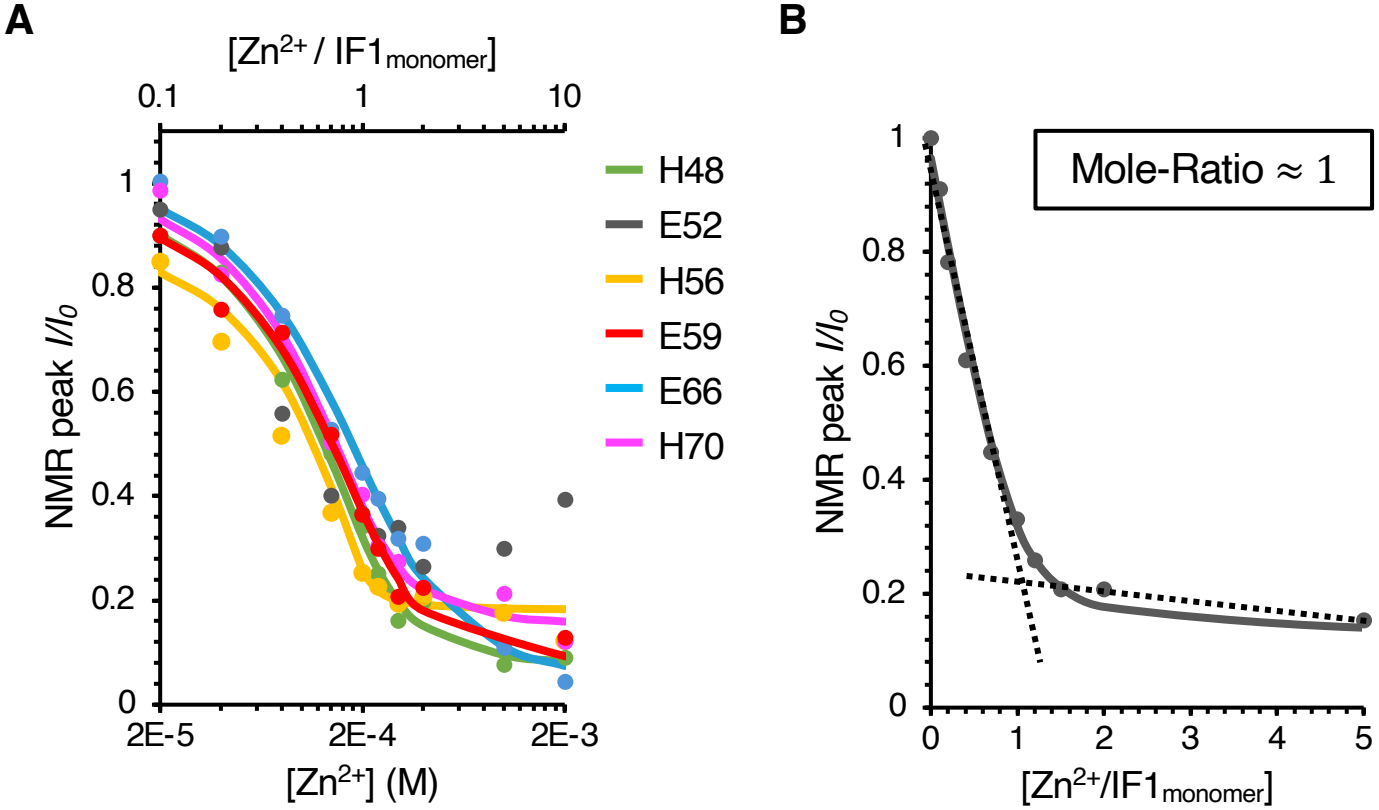
Zn²⁺ binding attenuates IF1 NMR resonances with an apparent stoichiometry of 1 Zn^2+^ per IF1 monomer. Normalized SOFAST-HMQC peak intensities, *I*/*I*_0_, from the Zn²⁺ titration shown in Figure 5 were plotted as a function of increasing ZnCl_2_ concentration. Experiments were performed at pH 5.3 with 236 µM IF1_monomer_. **(A)** Zn²⁺-dependent attenuation of selected IF1 resonances corresponding to residues implicated by the mutational screen. Solid lines represent fits to Eq. 4. The E52 trace is shown as individual points only and was not fit. The average apparent *K*_d_ calculated from H48, H56, and H70 was 17±12µM. **(B)** Mole-ratio plot using the averaged Zn²⁺-dependent attenuation of H48, H56, and H70 as a function of Zn²⁺ equivalents relative to IF1_monomer_. Dotted lines represent linear extrapolations of the attenuation and saturated phases. Their intersection indicates an apparent stoichiometry of approximately one Zn²⁺ ion per IF1_monomer_.

The signal attenuation curves in Figure 6A were fit to a quadratic binding model (Eq. 4) to obtain an additional estimate of the *K*_d_ for Zn^2+^ binding to IF1 at acidic pH (44). The apparent *K*_d_ value at pH 5.3 determined from the averaged H48, H56, and H70 traces was 17 ± 12 µM. The relatively large error in the dissociation constant is expected, since resonance attenuation reports residue-dependent broadening and exchange effects rather than direct metal occupancy. Using the mole-ratio method (51), we averaged the normalized peak intensities of the histidine resonances and plotted them against molar equivalents of Zn^2+^ relative to IF1_monomer_. This revealed an apparent stoichiometry of 1 zinc ion per monomer of IF1. The equivalent *K*_d_ and mole-ratio analyses were not applied to the Cu^2+^ titration (Figure S9) because signal attenuation was dominated by paramagnetic broadening.

### PAR assays reveal low-micromolar metal affinity and near-stoichiometric binding by IF1

The thermal stability and NMR experiments simultaneously report on metal-protein binding and changes in IF1 oligomerization. To obtain a direct experimental readout on metal-protein affinity, we performed competition experiments using the chromogenic chelator 4-(2-pyridylazo)resorcinol (PAR). The formation of Zn(PAR)₂ or CuPAR was monitored spectrometrically in the absence or presence of IF1 (Figure 7A, Figure S10) in 10 mM MOPS pH 6.8 containing 50 mM NaCl. At this pH, both Zn^2+^ and Cu^2+^ increased the thermal stability of IF1 as monitored by CD (Figure 2) and effectively promoted higher-order oligomer formation in crosslinking experiments (Figure 3). Both Zn^2+^ and Cu^2+^ competition experiments showed that IF1 reduces the formation of metal-PAR complexes, indicating that IF1 and PAR compete for the binding of free metal. The metal affinities for PAR and IF1 were determined using metal-binding models specific to their metal-PAR stoichiometries (Zn(PAR)_2_ and CuPAR) and are summarized in Table 2.

**Figure 7.**
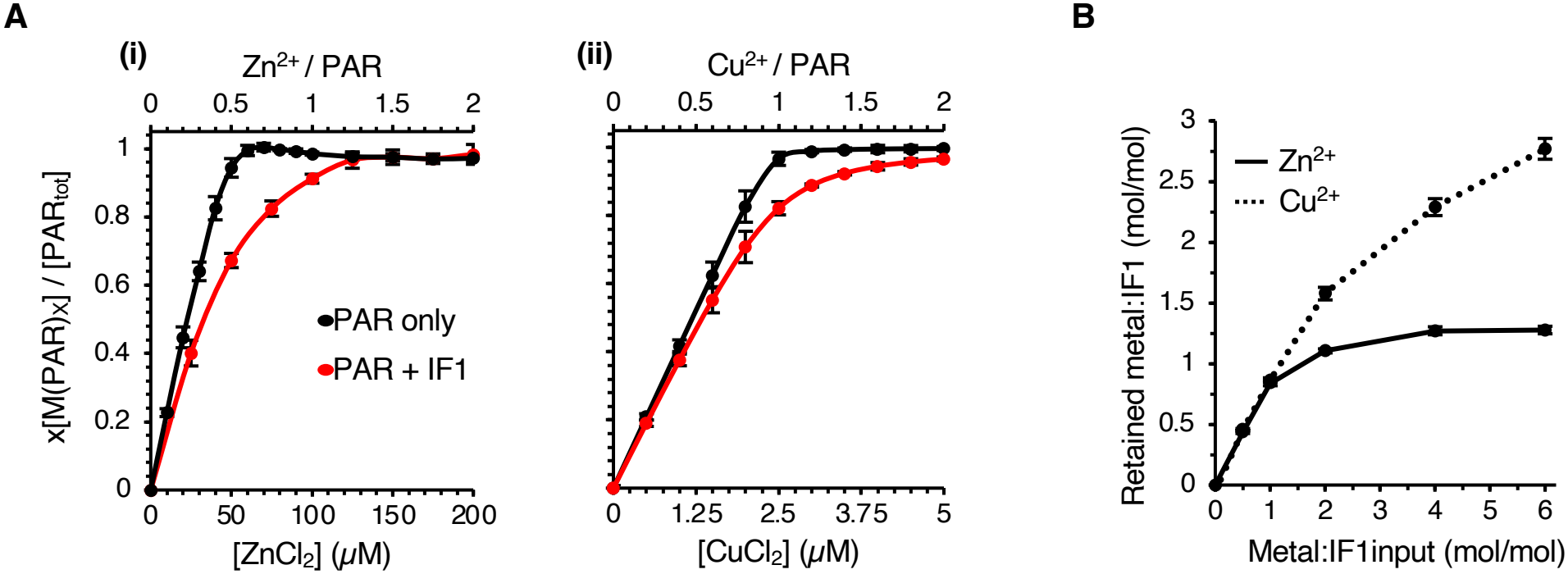
IF1 competes with PAR for Zn²⁺ and Cu²⁺ binding. **(A)** These plots represent the PAR-IF1 competition models used to determine the equilibrium constants reported in Table 2. Formation of Zn(PAR)_2_ and CuPAR was monitored during titration of ZnCl_2_ or CuCl_2_ into PAR alone (black) or PAR containing IF1 (red). (i) Zn²⁺ titrations were performed with 100 µM PAR in the absence or presence of 100 µM IF1_monomer_, and Zn(PAR)_2_ formation was monitored at 492 nm. (ii) Cu²⁺ titrations were performed with 2.5 µM PAR in the absence or presence of 20 µM IF1_monomer_, and CuPAR formation was monitored at 510 nm. The metal titrations were performed in 10 mM MOPS, pH 6.8, containing 50 mM NaCl. Data are shown as mean ± SD from 3 independent experiments. Measurements were performed in 10 mM MOPS, pH 6.8, containing 50 mM NaCl. **(B)** The metal:IF1 stoichiometry was measured by incubation of IF1 with the indicated molar excess of metal (metal:IF1 input), followed by removal of unbound ions using a desalting column. Metal concentrations in the recovered IF1 fractions were quantified using PAR calibration curves, and the stoichiometry was calculated as moles of recovered metal per mole of recovered IF1_monomer_. Data are shown as mean ± SD from 3 independent experiments (n=3).

**Table 2.**
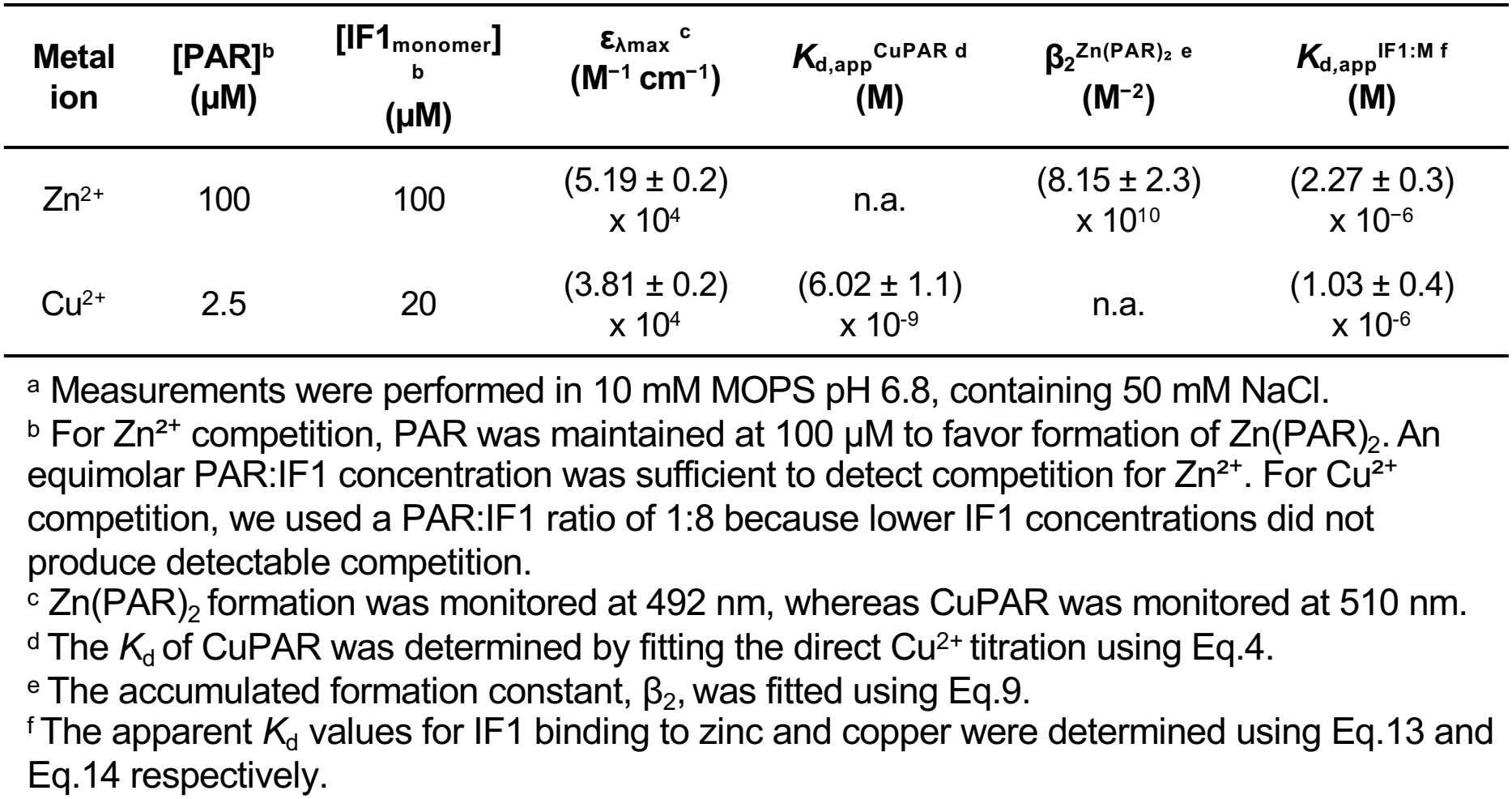
PAR competition assay-determined apparent affinities of IF1 for Zn^2+^ and Cu^2+ a^.

| **Metal ion** | **[PAR]<sup>b</sup>**<br>**(µM)** | **[IF1<sub>monomer</sub>]<sup>b</sup>**<br>**(µM)** | **ε<sub>λmax</sub> <sup>c</sup>**<br>**(M<sup>−1</sup> cm<sup>−1</sup>)** | ***K*<sub>d,app</sub><sup>CuPAR d</sup>**<br>**(M)** | **β<sub>2</sub><sup>Zn(PAR)₂ e</sup>**<br>**(M<sup>−2</sup>)** | ***K*<sub>d,app</sub><sup>IF1:M f</sup>**<br>**(M)** |
|---|---|---|---|---|---|---|
| Zn<sup>2+</sup> | 100 | 100 | (5.19 ± 0.2) x 10<sup>4</sup> | n.a. | (8.15 ± 2.3) x 10<sup>10</sup> | (2.27 ± 0.3) x 10<sup>−6</sup> |
| Cu<sup>2+</sup> | 2.5 | 20 | (3.81 ± 0.2) x 10<sup>4</sup> | (6.02 ± 1.1) x 10<sup>-9</sup> | n.a. | (1.03 ± 0.4) x 10<sup>-6</sup> |

<sup>a</sup> Measurements were performed in 10 mM MOPS pH 6.8, containing 50 mM NaCl.
<sup>b</sup> For Zn²⁺ competition, PAR was maintained at 100 µM to favor formation of Zn(PAR)<sub>2</sub>. An equimolar PAR:IF1 concentration was sufficient to detect competition for Zn²⁺. For Cu²⁺ competition, we used a PAR:IF1 ratio of 1:8 because lower IF1 concentrations did not produce detectable competition.
<sup>c</sup> Zn(PAR)<sub>2</sub> formation was monitored at 492 nm, whereas CuPAR was monitored at 510 nm.
<sup>d</sup> The *K*<sub>d</sub> of CuPAR was determined by fitting the direct Cu<sup>2+</sup> titration using Eq.4.
<sup>e</sup> The accumulated formation constant, β<sub>2</sub>, was fitted using Eq.9.
<sup>f</sup> The apparent *K*<sub>d</sub> values for IF1 binding to zinc and copper were determined using Eq.13 and Eq.14 respectively.

Figure 7A(i) compares the formation of Zn(PAR)_2_ across a ZnCl_2_ titration in the absence or presence of IF1. The PAR concentration in the Zn^2+^ competition series was 100 µM, as lower PAR concentrations lead to mixed ZnPAR and Zn(PAR)_2_ species, complicating the analysis (52). The PAR-only titration reached maximal Zn(PAR)_2_ formation with 0.5 molar equivalents of Zn^2+^ over PAR, confirming that Zn(PAR)_2_ was the predominant species under these experimental conditions. The PAR-only titration was used to calculate the extinction coefficient of Zn(PAR)_2_ at 492 nm from the slope of the linear portion of the Zn^2+^ titration, yielding ε_492_ = 5.19 ± 0.2 x 10^4^ M^-1^ cm^-1^. The formation constant, β_2,_ or the product of the two stepwise constants (β_2_ = *K*_1_ x *K*_2_), was 8.15 ± 2.3 x 10^10^ M^-2^, calculated using Eq. 9. For the competition experiments, we included IF1 in the ZnCl_2_ titration at equimolar IF1_monomer_:PAR. In the presence of IF1, Zn(PAR)_2_ complex formation saturated at nearly 1.25 molar equivalents of Zn^2+^ over PAR, indicating that IF1 acts as a competing ligand for free metal. Using the Zn(PAR)_2_ formation constant calculated from the PAR-only titration, Eq. 13 was used to determine an apparent 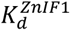 (2.27 ± 0.3 µM), which closely agrees with the *K*_d,app_ value from the CD analysis (3.1 ± 1 µM).

Figure 7A(ii) compares CuPAR formation over a CuCl_2_ titration in the absence or presence of IF1. In the PAR-only experiments, the metal complex formation saturated at equimolar Cu^2+^:PAR, indicating that CuPAR is the predominant species. The extinction coefficient, ε_510_, of CuPAR ((3.81 ± 0.2) x 10^4^ M^-1^ cm^-1^) was calculated from the linear portion of the CuCl_2_ titration. Using Eq. 4, we determined the 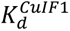 to be 6.02 ± 0.1 nM. For the Cu^2+^ competition experiments, we used IF1_monomer_ and PAR at 2.5 µM and 20 µM, respectively. We increased the ratio of IF1 to PAR because the CuPAR affinity was too strong to see a competing effect by IF1 at equimolar concentrations. In the presence of IF1, we observed a shift in the amount of CuCl_2_ needed to saturate CuPAR formation, indicating that IF1 competed with PAR for free Cu^2+^ binding. Using Eq. 14 and the previously determined 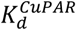 value, we calculated the apparent 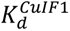 (1.03 ± 0.4 µM), which is in the same low-micromolar order as the CD-determined *K*_d,app_ value (1.9 ± 0.5 µM).

We next performed a metal retention assay to approximate the stoichiometry of metal-IF1 (Figure 7B). IF1 was incubated at room temperature with 0.5, 1, 2, 4, or 6-fold molar excess of ZnCl_2_ or CuCl_2_ for 30 minutes. Then, the unbound metal was removed with a PD Minitrap G-25 desalting column. The IF1-metal sample in the retained sample was diluted 4-fold in 8 M urea and further denatured in a 95°C heat block for 30 minutes. The protein concentration was determined from the pre-diluted samples without urea. The retained concentrations of Zn^2+^ and Cu^2+^ were determined using calibration curves of the PAR-metal complexes in matching buffer conditions. Both metals showed comparable retention up to equimolar incubation ratios, suggesting there is a shared metal-binding site. At higher metal:protein exposure ratios, Zn^2+^ retention saturated at approximately 1 metal ion per IF1_monomer_, consistent with the stoichiometry obtained using the mole-ratio method on the Zn^2+^ NMR titration series. Cu^2+^ retention increased further and plateaued at ∼2.5 metal ions per IF1_monomer._ The higher Cu^2+^ retention compared to Zn^2+^ likely reflects lower-affinity binding sites or non-specific association to the solvent-exposed Glu-rich clusters along the IF1 coiled-coil. This result reinforces the possibility that excess Cu^2+^ concentrations can promote additional lower-affinity Cu^2+^ associations, leading to protein misfolding as observed in the CD thermal denaturation experiments.

### Structural modeling suggests a metal-binding inter-dimer interface involving H48, H56, and H70

To complement the mutational screen results, we used AlphaFold3 (AF3) to predict the placement of Zn^2+^ and Cu^2+^ ions within the IF1 tetramer. Like the crystal structure of tetrameric bovine H49K-IF1 (PDB: 1GMJ) (Figure 8A), AF3 predicts the human IF1 tetramer to form as a dimer of dimers, with each dimer pair colored in blue and magenta (Figure 8B). The arrangement of these dimers, however, differs greatly: the crystal structure forms an extended fibril-like arrangement, whereas the AF3 prediction forms a compact tetramer with inter-dimer coiled-coil lateral associations. The registers of the coiled-coil also differ by one turn of a helix in the crystal bovine structure vs. the AF3 prediction. AF3 also predicts bovine IF1 (including the H49K variant) to fold as a compact tetramer, similar to the human form. This suggests that the fibril-like crystal structure could be influenced by crystal packing conditions, and that the differences between the dimer-dimer arrangements in the crystal bovine and AF3 human structures are not solely attributable to species sequence. We show the coiled-coil and tetramer interface in the human IF1 AF3 structure as a cartoon to reflect the high predicted local distance score (pLDDT > 90), whereas the N-terminal regions are shown as ribbon traces to reflect their lower predicted pLDDT confidence score and NMR-determined conformational flexibility.

**Figure 8.**
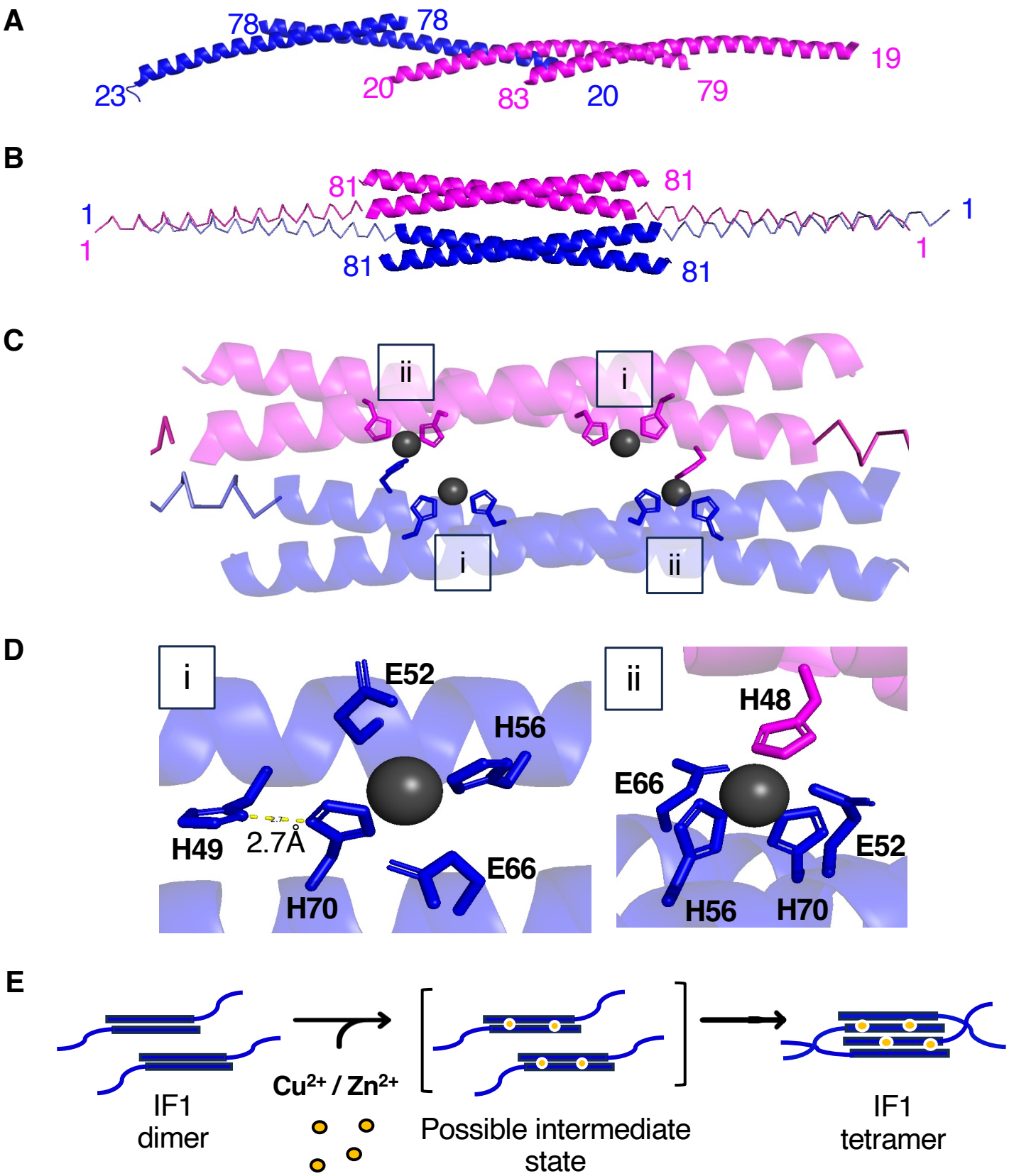
AF3 model of a metal-sensitive IF1 tetramer interface. **(A)** Crystal structure of the tetrameric bovine H49K-IF1 from Cabezon et al. (PDB: 1GMJ), shown with the two IF1 dimers colored blue and magenta. **(B)** AF3-predicted model of human tetrameric IF1. Coiled-coil regions are shown in cartoon representation, whereas the N-terminal regions are shown as ribbon traces to reflect their lower predicted confidence and NMR-confirmed conformational flexibility. **(C)** Expanded view of the AF3-predicted tetramer placing the metal-coordination sites at the inter-dimer interface. The boxes labeled (i) and (ii) indicate the regions enlarged in (D). **(D)** Close-up views of two predicted metal-coordination environments. Site (i) contains H49, H56, H70, E52, and E66 within the coiled-coil interface, with the H49-H70 distance indicated. Site (ii) contains H48 from one dimer positioned near H56, H70, E52, and E66 from the opposing dimer. **(E)** Working model in which Zn²⁺ and Cu²⁺ promote or stabilize IF1 tetramer formation by bridging residues at the inter-dimer interface.

Based on the NMR attenuation data and the PAR-determined metal-protein stoichiometries, we modeled the IF1 tetramer with four metal ions without experimental restraints or structural templates supplied to guide metal placement (Table S2). The addition of metals did not affect the global structure of the predicted tetramer. AF3 placed Zn²⁺ and Cu²⁺ in nearly identical candidate metal-sensitive regions at the tetramer interface; therefore, the black spheres in Figure 8C and 8D represent both metal ions. The coiled-coil regions forming the predicted metal-binding sites had high local structural confidence scores (pLDDT > 90), as well as low predicted aligned error (PAE), providing further confidence in the relative positioning of IF1 chains within the tetramer (Figure S11).

The predicted metal-binding regions were enriched in the same histidine residues implicated in our alanine-substitution screen, particularly H56 and H70, with H48 involved in stabilizing the dimer-dimer interface at certain sites (Figure 8D). All four binding sites within the tetramer interface show coordination of the metal ion by H56 from one chain and H70 from the opposite chain within one coiled-coil (Figure 8 D(i)). Other peripheral residues to the metal are E52 and E66; however, these side chains appear too far from the metal to participate in direct coordination. Two of the four metal-binding sites have a third coordinating histidine, H48, from the opposite dimer (Figure 8D(ii)). This arrangement suggests that Zn^2+^ and Cu^2+^ act as an inter-dimer bridge, which is likely responsible for stabilizing the tetrameric ensemble. The distances between Zn^2+^ and Cu^2+^ and the coordinating/proximal residues are listed in Table S3, with sites (i) and (ii) referring to the distinct environments identified in Figure 8D (i) and (ii), respectively. In Figure 8D(i), we highlight the intra-dimer proximity of H49 to H70 to suggest that the loss of sensitivity to metal in the H49A mutant could be due to changes in coiled-coil packing near the metal-coordinating site rather than direct involvement in metal-binding.

Based on observations from the metal retention assay that Cu^2+^ can bind IF1 with a higher stoichiometry than Zn^2+^, we searched for other possible binding regions by docking six metal ions per IF1 tetramer. AF3 predicted an additional putative binding site with Cu^2+^ being coordinated by H48 and H49 from opposite dimers (Figure S12). Together, the AF3 predictions strongly support the conclusions derived from the CD, crosslinking, mutagenesis, and NMR data that Zn^2+^ and Cu^2+^ stabilize IF1 tetramers by forming inter-dimer contacts within the tetramer interface (Figure 8E).

## Discussion

In this study, we identified transition metal binding as a modulator of IF1 oligomerization, with Zn^2+^ and Cu^2+^ promoting the formation or stabilization of the non-inhibitory tetrameric state. Most examples of metal-binding coiled-coils in the literature are either engineered (53, 54) or coordinate metals through sites positioned outside the heptad repeat core (55). IF1 is notable for having several conserved histidines (H49, H56, H70) within interfacial **d** positions of its heptad repeats (7), which are typically occupied by non-polar residues in other coiled-coils. While these histidines, specifically H49, have been implicated in the pH-dependent oligomerization of IF1 (13), our data suggest that this atypical arrangement constitutes a metal-responsive interface that couples divalent metal binding to changes in the IF1 oligomerization state. During the initial metal screen against IF1, we found that Zn^2+^, Cu²⁺, Ni²⁺, and Cd²⁺ stabilized IF1 in thermal denaturation experiments. Zn^2+^ and Cu^2+^ had the strongest stabilizing effect and were selected for subsequent detailed analyses because of their physiological relevance.

The results presented herein strongly suggest that exposure to Zn^2+^ or Cu^2+^ shifts the oligomeric distribution of IF1, promoting and/or stabilizing the tetrameric species. The mutational screen and AF3 modeling identified H48, H56, and H70 as contributing metal coordination ligands, with E52 showing Cu^2+^-specific effects on thermal stability. We note here that histidine-to-alanine substitutions of these residues did not entirely abolish the metal-induced thermal stabilization. This residual sensitivity highlights a built-in redundancy in the metal-responsive interface, and that neighboring histidines such as H49 and H55 could partially compensate for the loss of a single ligand. AF3 predicts that residues H48, H56, and H70 lie at the interface of the modeled tetramer, with H48 from one dimer directly across H56 and H70 from the opposing dimer, and the metal forming an inter-dimer bridge. This model is consistent with the metal-induced increase in IF1’s thermal stability and the increase in tetramer population observed in the crosslinking experiments. Notably, the AF3 structures of the apo and metal-bound tetramer are nearly identical, suggesting that the tetrameric arrangement is already compatible with metal coordination and does not require major conformational reorganization to bind metal ions. High-resolution structural studies will be required to establish the specific ligands and coordination geometries for each metal.

Interestingly, the CD thermal stability experiments revealed that Zn^2+^ and Cu^2+^ affect IF1 with distinct pH preferences. Zn^2+^ had the greatest stabilizing effect at alkaline and near-neutral pH, with no measurable effect at pH 5.3. This suggests that, in addition to binding to dimers (as seen in the NMR experiments), Zn^2+^ can bind pre-formed tetramers, stabilizing the oligomer. In contrast, Cu^2+^-induced stabilization was favored at acidic and near-neutral pH, whereas at alkaline pH, Cu^2+^ did not impact stability up to stoichiometric metal and led to aberrant folding at higher metal concentrations. The lack of Cu^2+^-induced stabilization at alkaline pH suggests that Cu^2+^ can induce IF1 oligomerization, but does not stabilize preformed tetramers in the same manner as Zn^2+^, likely due to differences in their preferred coordination geometries. Previous studies have identified the histidine-rich core of the IF1 coiled-coil as a pH switch, using histidine protonation to regulate oligomerization (8, 13). This study now suggests that transition metal coordination involving the same histidine-rich regions acts in concert with pH modulation. That is, protonation and metal coordination may represent two distinct inputs that operate through the same unusual His-rich coiled-coil to regulate assembly.

We propose a two-stage model coupling metal binding to IF1 oligomerization and stabilization. First, at the dimer level, H56 and H70 from opposite subunits within the coiled-coil bind the metal ion as shown in Figure 8D(i). Although this event may not cause tetramerization directly, the change in the electrostatic environment upon metal binding could affect the pH threshold or pKa of the neighboring histidines that modulate pH-dependent oligomerization, favoring the tetramer-competent conformation. Second, once the tetramer is formed, H48 from the second dimer is positioned directly across from the H56/70 site, potentially providing the inter-dimer link that stabilizes the tetramer assembly (Figure 8D(ii)).

PAR competition experiments yielded low-µM apparent affinities at pH 6.8 for both Zn^2+^ (∼2.3 µM) and Cu^2+^ (∼1.0 µM), generally consistent with the *K*_d,app_ values obtained from the concentration dependence of metal-induced thermal stabilization. Although these methods report different physical processes, their convergence supports a direct, relatively medium-affinity interaction of both metals with IF1. Importantly, solution NMR experiments demonstrated that metal binding is reversible by EDTA. This reversibility indicates that IF1 could respond dynamically to spikes in mitochondrial metal concentration, with increased levels inactivating the ATP synthase inhibitor, and return to basal metal concentrations restoring the apo conformation of IF1.

The *K*_d_ values of Zn^2+^ and Cu^2+^ binding determined in this study are too high for IF1 to be bound by free metal under physiological conditions, as the intracellular concentrations of labile metals are tightly regulated in accordance with the Irving-Williams affinity series, with the highest affinity metals found at lowest concentrations. This avoids mismetallation of proteins that bind lower-affinity metals (56). However, mitochondria contain labile, nonproteinaceous low-molecular-mass (LMM) metal complexes that are proposed to ‘shelter’ metals, reducing their toxic side effects while keeping them accessible enough to metallate nascent (apo) proteins that have *K*_d_’s in the low micromolar range (29, 57). Therefore, despite the low concentration of free Zn^2+^ and Cu^2+^ in the mitochondrial matrix, these LMM metal complexes could potentially metallate IF1 under physiological conditions.

Under conditions of cellular dysfunction in cancer, cardiovascular, and neurological diseases, disrupted metal homeostasis can lead to a surge of zinc and copper in mitochondria (18–25). The downstream effects of Zn^2+^ and Cu^2+^ accumulation in mitochondria closely overlap with physiological conditions in which the regulation of ATP synthase by IF1 is important. In the case of Zn^2+^, the accumulation of metal during ischemic injury is linked to loss of mitochondrial membrane potential, mPTP opening, and release of pro-apoptotic factors (27, 58). Cu^2+^ imbalance in mitochondria is similarly associated with ischemia/reperfusion injury and copper-dependent cell death (20, 59). The findings of this study suggest that metal inactivation of IF1 during mitochondrial stress could play different roles depending on the cellular context. For example, in ischemia-reperfusion, where IF1 plays a pro-survival role by inhibiting hydrolysis of ATP by ATP synthase, metal inactivation of IF1 could exacerbate ATP depletion. Conversely, metal inactivation of IF1 could sensitize cancer cells to anoxic conditions, possibly increasing their susceptibility to cell death in the absence of available oxygen. Additionally, metal-mediated tetramerization of IF1 could help maintain metal homeostasis under physiological conditions. For instance, heavy metal detoxification and efflux from mitochondria is mediated by metal transporters in the inner mitochondrial membrane that use ATP hydrolysis or the proton motive force to drive efflux (60, 61). Ion accumulation in the matrix could tetramerize/ inactivate IF1, freeing ATP synthase to run forward and synthesize ATP, or to run in reverse to maintain the proton gradient; both energy sources could be used for metal efflux. Although these are hypothetical interpretations, our findings provide a rationale for investigating how mitochondrial metal availability affects IF1 regulation in cells.

Taken together, our results identify reversible transition metal binding as a previously unrecognized modulator of IF1 oligomerization. In cooperation with pH-dependent IF1 assembly, this work establishes a multi-input mechanism that relates mitochondrial metal concentration with ATP synthase regulation. Future directions to further investigate this relationship include assessment of: (i) endogenous IF1 metallation in mitochondria, (ii) metal-dependent IF1 tetramerization in cells, (iii) altered IF1-ATP synthase association in cells upon experimental Zn/Cu manipulation, and (iv) altered ATP synthase activity or regulation caused by IF1 manipulation.

## Experimental procedures

### Cloning, expression, and purification of human IF1

The human ATP5IF1 sequence encoding residues G26-D106 was cloned into a pET-28a vector (Blue Heron Biotechnology, Bothell, WA). These residues correspond to positions 1-81 of mature IF1, with the numbering throughout the manuscript referring to the mature human ATP5IF1 sequence. The construct was codon-optimized for expression in *Escherichia coli* and included an N-terminal 6xHis tag followed by a TEV protease cleavage site. The construct was verified by whole-plasmid sequencing using Oxford Nanopore Technology (Plasmidsaurus, Louisville, KY). The plasmid was transformed into *Escherichia coli* C41 (DE3) cells, and 500 mL cultures were grown at 37°C in 2×YT medium. For ^15^N-labeled IF1, cells were grown in M9 minimal medium (47.7 mM Na_2_HPO_4_, 22 mM KH_2_PO_4_, 8.6 mM NaCl, 2 mM MgSO_4_, 5 µM FeCl_3_, 5 µM CaCl_2_, 4 ml/L glycerol and 1 g/L ^15^NH_4_Cl). Kanamycin (25 mg/L) was included in the growth medium to maintain the selection of the pET expression vector. Expression was induced at OD_600_ = 0.6 with 0.64 mM isopropyl thio-β-D-galactoside (IPTG), and cells were grown for an additional 20 hours at 25°C. The cells were harvested by sedimentation at 3,470 g using a Sorvall Lynx 6000 fixed-angle rotor (Thermo Fisher Scientific, Waltham, MA), and the pellets were flash-frozen and stored at −80°C.

Human IF1 and the alanine-substitution variants were purified as described previously (49). The purified protein was buffer-exchanged into water by three sequential passes through a PD-10 desalting column (Cytiva, Marlborough, MA), lyophilized, and stored at −80°C. Purity was assessed with SDS-PAGE followed by Coomassie Blue G-250 staining, showing a single prominent band at the expected molecular weight of IF1. For each experiment, a lyophilized aliquot of IF1 was resuspended directly in the appropriate assay buffer. Protein concentrations were determined using the Qubit™ Protein Assay Kit on a Qubit™ 4 Fluorometer (Thermo Fisher Scientific, Waltham, MA) following the manufacturer’s instructions. We used the chromogenic metal indicator PAR, with a detection limit of ∼ 0.02 µg/ml (62), to assess trace metal contamination of IF1 in 6 M urea. No detectable color change corresponding to metal-PAR complex formation was observed.

### Generation of IF1 mutants

Site-directed mutagenesis using the *pET-28a-IF1*(*26–106*) plasmid as a template was carried out by PCR with Q5 Hot Start High-Fidelity DNA Polymerase (New England Biolabs, Ipswich, MA) for 25 cycles following the manufacturer’s instructions. The PCR products were treated with the KLD Enzyme Mix (New England Biolabs, Ipswich, MA) to digest the parental plasmid and to phosphorylate and ligate the amplified DNA. The resulting constructs were transformed into NEB 5-alpha Competent *E. coli* (New England Biolabs, Ipswich, MA). All variants (*IF1-H48A, IF1-H49A, IF1-E52A, IF1-H55A, IF1-H56A, IF1-E59A, IF1-E61A, IF1-E66A, IF1-E68A, and IF1-H70A*) were confirmed by whole-plasmid sequencing (Plasmidsaurus, Louisville, KY). We used the same protein expression system in *Escherichia coli* C41 (DE3) and the same purification procedure as for WT IF1.

### Protein stability analysis using circular dichroism

We monitored the thermal stability of IF1 using a Chirascan V100 Circular Dichroism Spectrometer (Applied Photophysics, Charlotte, NC). Experiments were performed with 5 µM IF1_monomer_ containing 50 mM NaCl and the buffer needed for each pH: 10 mM MES for pH 5.3, or 10 mM MOPS for pH 6.8 and 7.9. During ZnCl_2_ and CuCl_2_ titrations, NaCl was adjusted to compensate for the ionic strength contributed by the divalent metal chloride salts. For this adjustment, a 10 mM MES or MOPS buffer with 40 µM metal chloride and 49.88 mM NaCl was used as the stock for subsequent serial dilutions in a matching buffer without metal chloride and 50 mM NaCl. All measurements were performed in a 1 mm path-length quartz cuvette. Thermal denaturation was monitored at 222 nm over a measured sample temperature range of approximately 20-86 °C, except for the pH 5.3 experiments, where a lower temperature of 10 °C was used to define the folded baseline. The programmed temperature ramp was set to 5 °C min⁻¹, with 5 s signal averaging per data point, and a 1 nm bandwidth.

The apparent melting temperatures (*T*ₘ) and van’t Hoff enthalpies (Δ*H*_vH_) were calculated by fitting CD-monitored thermal denaturation curves to a two-state unfolding model as described previously (63). Raw mean residue ellipticity values were baseline-corrected by fitting the folded and unfolded baselines by linear regression and extrapolating across the full temperature range. The observed fraction folded at each temperature was calculated using Eq. 1:

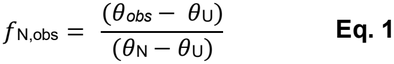

where θ_obs_ is the observed ellipticity, θ_N_ is the extrapolated native baseline, and θ_U_ is the extrapolated unfolded baseline. For metal-stabilized IF1 samples whose thermal unfolding curves did not reach the unfolded baseline at the upper temperature limit, fits were performed by constraining the unfolded baseline parameters (slope and y-intercept) to those determined for the corresponding metal-free IF1 sample. Notably, this constraint assumes that the unfolded state of the metal-containing IF1 sample has the same ellipticity at 222 nm and temperature dependence in the presence and absence of metals. Curves exhibiting non-cooperative or irreversible unfolding behavior were excluded from two-state analysis. Following the Greenfield two-state model to determine the T_m_ and Δ*H_vH_* using circular dichroism (63), the unfolding constant (*K)* at each temperature was calculated as:

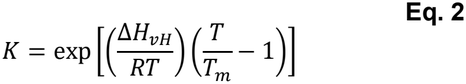

where *R* is 1.987 cal mol^−1^ K^−1^ and *T* is temperature in Kelvin (63). The fitted fraction folded was calculated using:

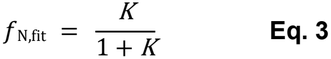

The Δ*H*_vH_ and *T*_m_ values were fitted using Excel Solver by minimizing the sum of squared residuals between *f_N,obs_ and f_N,fit_*. *T*_m_ was reported as the midpoint of the unfolding transition. This form of the equation assumes that Δ*C*_p_ = 0, so that Δ*H* and Δ*S* are temperature-independent.

The Δ*T*_m_ (*T*_m,metal_ – *T*_m,apo_) for each unfolding series as a function of metal added was used to calculate the concentration of metal-bound IF1 [MP] using the quadratic equation:

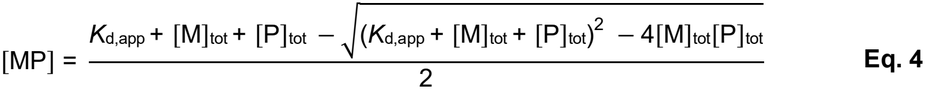

where [M]_tot_ is the total added metal concentration, and [P]_tot_ is the total concentration of IF1 (44). The fraction of metal-bound (*f_bound_*) IF1 was then:

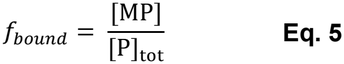

And thermal stabilization was fit to:

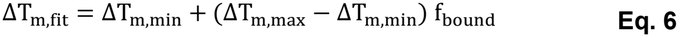

Excel Solver was used to fit the *K*_d,app_ for metal binding to IF1 by minimizing the sum of squared residuals between Δ*T*_m,measured_ and Δ*T*_m,fit_.

The molar residue ellipticity (MRE) from Supplemental Figures S3, S4, S6 was calculated using:

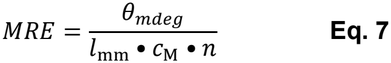

Where *θ_mdeg_* is raw ellipticity in millidegrees, *l_mm_* is path length in millimeters, *c* _M_ is protein concentration in M, and *n* is the number of residues per monomer.

### Crosslinking analysis with DSSO

The amine-reactive crosslinker DSSO (Thermo Fisher Scientific, Waltham, MA) and SDS-PAGE were used to assess IF1 oligomeric distribution at varying CuCl₂ and ZnCl₂ concentrations. DSSO was prepared fresh in DMSO as a 39 mM stock solution. Crosslinking reactions contained 10 mM MOPS, pH 6.8, 50 mM NaCl, 5 µM IF1 monomer, 500 µM DSSO, and 0-40 µM ZnCl₂ or CuCl₂. The final DMSO concentration was 1% and was maintained constant across all samples. Reactions were incubated for 1 h at room temperature without agitation and quenched by addition of Tris, pH 6.8, to a final concentration of 40 mM. Tris-tricine SDS sample buffer was added to the quenched samples, and samples were heated at 95°C for 5 min before loading onto a 13% Tris-tricine SDS-PAGE gel. Protein bands were visualized with Coomassie Brilliant Blue, and gels were imaged using an iBright FL1500 imaging system (Thermo Fisher Scientific). The densitometry analysis was performed using the iBright Analysis Software. We defined regions of interest around the resolved bands and quantified the signal intensity (*I*) as the background-corrected volume using the software’s rolling background correction algorithm. The tetramer fraction (f_tetramer_ = *I*_tetramer_ / (*I*_dimer_ + *I*_tetramer_)) was calculated for each metal treatment. A total of three crosslinked titrations were performed for each ZnCl_2_ and CuCl_2_ experiment. We assessed statistical significance across the tetramer fraction means by one-way ANOVA followed by Dunnett’s multiple comparisons test versus apo (\*\**p* < 0.01, \*\*\*\**p* < 0.0001).

### NMR spectroscopy

Sample pH and temperature were optimized for NMR, leading to best-quality spectra for the dimer at a pH of ∼5 and 37°C (49). These optimization experiments were performed on a Varian INOVA 600 MHz spectrometer. Samples contained 150 µM IF1_monomer_ in 25 mM potassium phosphate, 200 mM NaCl, and 10% D_2_O. We acquired 2D ¹H–¹⁵N SOFAST-HMQC spectra (64) using 64 increments in the indirect dimension, 16 scans per increment, and a recycle delay of 0.2 s. The pH titration (pH 2.7-8) was performed at 37°C, adjusting the pH with 2 N NaOH or 2 N HCl. The temperature optimization (15-40°C) was performed at pH 5.3.

The metal titration NMR experiments were performed at 37°C on a Bruker AVANCE NEO 600 MHz spectrometer equipped with a cryogenic probe. 2D ¹H–¹⁵N SOFAST-HMQC spectra (64) were acquired using the Bruker pulse sequence *sfhmqcf3gpph*. Spectra were collected with 64 transients averaged, 2048 points in the direct ^1^H dimension, and 128 points in the indirect ^15^N dimension. The relaxation delay was 0.1 s. The samples contained 240-260 µM (monomer concentration) ^15^N-IF1 in 25 mM MES buffer pH 5.3, 150 mM NaCl, and 10% D_2_O. For metal titrations, ZnCl₂ or CuCl₂ were sequentially added to ^15^N-labeled IF1, and spectra were recorded after each addition. We titrated ZnCl_2_ at 0.1, 0.2, 0.4, 0.7, 1, 1.2, 1.5, 5, and 10 molar equivalents relative to IF1_monomer_. We followed the same sequence up to 1-molar equivalent for the CuCl_2_ titration. Further Cu^2+^ additions broadened coiled-coil resonances beyond detection. After adding the highest metal concentration, we added EDTA to a final concentration of 5 mM and acquired an additional spectrum to confirm the reversibility of the metal-dependent spectral changes. Previously determined peak assignments were used as a reference for this analysis (49). AnalysisAssign Version 3 (65) was used to measure the peak height values from the ^1^H-^15^N SOFAST-HMQC spectra, which were normalized to the apo spectrum and reported as *I/I*_0_. Equation 4 was used to calculate [MP], by fitting NMR peak *I/I*_0_ from H48, H56, and H70 as a function of metal concentration (44). The *K*_d_ values obtained from this analysis are apparent dissociation constants because the NMR signal attenuation reflects a combination of metal binding, exchange broadening, and oligomeric transitions.

### PAR competition assay for determination of apparent metal-binding affinities

Metal-protein competition assays were performed using 4-(2-pyridylazo)resorcinol (PAR) (Sigma Aldrich, St. Louis, MO) as a chromogenic metal-binding probe. The metal titrations were carried out at room temperature in 10 mM MOPS, pH 6.8, containing 50 mM NaCl. These titrations were performed in the presence of either PAR only, or PAR and IF1 and the metal was not preincubated with either of the competing ligands. The apparent dissociation constants of metal binding to IF1 were determined using the ligand-protein competition models described by Young and Xiao (44). The extinction coefficient and formation constant of PAR-metal complexes are known to be sensitive to experimental conditions such as pH and ionic strength. We therefore experimentally obtained these values to match the competition assay conditions. Our values were consistent with previously published ranges (52).

### Zn²⁺ competition with PAR

Zn²⁺ competition assays contained 100 µM PAR in the absence or presence of 100 µM IF1_monomer_. The high PAR concentration was used to favor formation of the 1:2 Zn(PAR)₂ complex and minimize contributions from the 1:1 ZnPAR species. ZnCl₂ was titrated and formation of Zn(PAR)₂ was monitored from the absorbance at 492 nm using a GENESYS 180 UV-visible spectrophotometer (Thermo Fisher Scientific, Waltham, MA). The apparent molar extinction coefficient of Zn(PAR)₂, ε_492_, was determined from the slope of the linear region of the PAR-only Zn²⁺ titration. The concentration of Zn(PAR)₂ at each titration point was then calculated from the Beer-Lambert relationship:

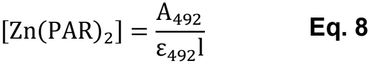

where A_492_ is the measured absorbance and l is the optical path length. The accumulated formation constant (β_2_) for Zn(PAR)₂ was defined as:

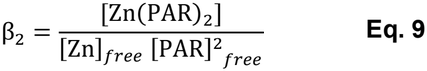

with:

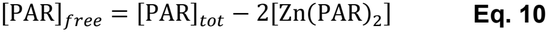

combining Eq. 9 and Eq. 10:

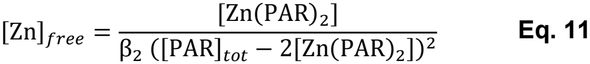

To determine the conditional *β*_2_ value for Zn(PAR)₂ under the experimental conditions, the PAR-only titration was fitted using the metal mass balance equation:

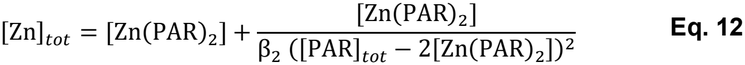

Competition data collected in the presence of IF1 were fitted using the mass-balance expression derived for competition between a protein and a 1:2 metal-ligand complex:

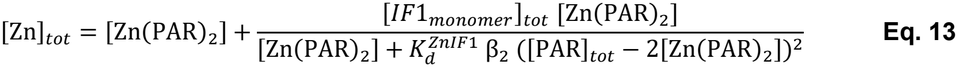

Where 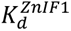 is the apparent dissociation constant for Zn^2+^ binding to IF1. Metal ion competition curves were fit by nonlinear least-squares regression using Eq. 13, with *β*_2_, total PAR, and total IF1 as fixed values and apparent 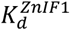 analyzed as the fitted parameter.

### Cu²⁺ competition with PAR

Cu²⁺ competition assays were performed with 2.5 µM PAR in the absence or presence of 20 µM IF1_monomer_. A low PAR concentration and an eightfold molar excess of IF1 were required because higher PAR concentrations prevented detectable competition by IF1. Formation of CuPAR was monitored at 510 nm. The apparent *K*_d_ of CuPAR was determined by fitting the fraction of CuPAR/PAR_tot_ as a function of Cu^2+^ using Eq.4. The dissociation constant of CuPAR was used to calculate the *K*_d_ for Cu^2+^ binding to 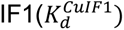, where the PAR-IF1 competition curve was fitted using the following rearranged mass-balance equation (44):

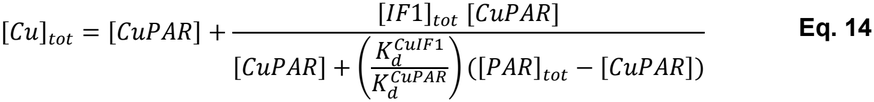

### PAR-based determination of metal:IF1 stoichiometry

The metal retention experiments were performed in 10 mM MOPS, pH 6.8, containing 50 mM NaCl. 40 µM IF1 was incubated with a 0.5, 1, 2, 4, and 6 molar equivalents of ZnCl_2_ or CuCl_2_ for 30 minutes at room temperature in a final volume of 300 µL. The unbound metal was removed using a PD MiniTrap^TM^ G-25 desalting column (Cytiva, Marlborough, MA). We added 250 µL of the desalted samples to 750 µL of 8 M urea (final urea concentration 6 M) and incubated for 30 min in a 95°C heat block to release the protein-bound metal. The samples were cooled for 30 min at room temperature in a water bath. Complete unfolding of IF1after cooling was assessed by CD spectroscopy. Lastly, PAR was added to a final concentration of 100 µM and the CuPAR and Zn(PAR)_2_ formation were measured spectrometrically at 510 and 492 nm respectively. The concentration of metal in solution was determined using calibration curves for CuPAR and Zn(PAR)_2_ in the equivalent urea-containing buffer and heating/cooling treatment. The protein concentration in the desalted sample was measured before adding urea using the Qubit™ Protein Assay Kit on a Qubit™ 4 Fluorometer (Thermo Fisher Scientific, Waltham, MA).

### AlphaFold structure prediction

Structural models of the IF1 tetramer were generated using AlphaFold 3 (AF3) (66) through the AlphaFold Server. The metal-binding predictions were modeled with four copies of mature human IF1 (UniProt Q9UII2 residues G26–D106, accessed on 10/23/26) and 2, 4, or 6 Zn^2+^ or Cu^2+^ ions as additional entities. Experimental restraints or structural templates were not provided to guide metal placement in the computational predictions. A total of five models per prediction were generated using a single random seed and 10 recycling iterations. These models were ranked based on the confidence scores assigned by the AlphaFold Server: predicted local distance difference test (pLDDT), predicted aligned error (PAE), predicted TM-score (pTM), and interface predicted TM-score (ipTM) (Table S2, Figure S11). The highest-ranked models were used for structural analyses. The distances between the predicted metal positions and protein sidechain donor atoms were used to identify candidate metal-coordinating residues (Table S3). The distances measured between metal and imidazole nitrogens are consistent with previously reported bond lengths in high-resolution protein structures (67). The consistency of predicted metal-coordination environments was assessed across all five models.

### Experimental rigor and statistical analysis

The quantified data reported as mean ± standard deviation correspond to three independent experiments. Statistical analyses for DSSO crosslinking experiments were performed using GraphPad Prism, using three independent crosslinking reactions per condition (n = 3). Significance was determined using one-way analysis of variance (ANOVA), followed by Dunnett’s multiple-comparisons test against the apo control. Statistical significance was defined as p < 0.05, with \*\**p* < 0.01, \*\*\*\**p* < 0.0001.

## Data availability

All data are contained within the manuscript and supporting information document.

## Supporting information

This article contains supporting information (12).

## Author contributions

J.J.: conceptualization, methodology, investigation, formal analysis, validation, visualization, supervision, and writing - original draft. K.P.J.: investigation and validation. A.T.A.: conceptualization, methodology, formal analysis, supervision, writing – review & editing. N.N.A.: conceptualization, methodology, formal analysis, supervision, writing – review & editing, funding acquisition.

## Funding and additional information

This work was supported by the National Institutes of Health (Grant RO1-AG065879) to N.N.A.

## Abbreviations

The abbreviations used are:

AF3: AlphaFold3;
CD: circular dichroism;
DSSO: disuccinimidyl sulfoxide;
HSAB: hard and soft acids and bases;
IF1: inhibitory factor 1;
iPTM: interface predicted template modeling score;
LMM: low molecular mass;
MRE: mean residue ellipticity;
mPTP: mitochondrial permeability transition pore;
NMR: nuclear magnetic resonance;
PAE: predicted aligned error;
PAR: 4-(2-pyridylazo)resorcinol;
pLDDT: predicted local distance difference test.

