## Supplemental for "Metal-dependent oligomerization of the IF1 coiled-coil suggests a mechanism for regulating mitochondrial ATP synthase inhibition"


### Supporting Information

### Supporting Tables



| | Page |
|---|---|
| **Supporting Table 1.** Comparison of Tm values across IF1 constructs in the absence or presence of 10 µM $Zn^{2+}$ or $Cu^{2+}$. | S1 |
| **Supporting Table 2.** Comparison of AlphaFold 3 prediction parameters and confidence scores for the IF1 tetramer modeled with four $Cu^{2+}$ or $Zn^{2+}$ ions. | S1 |
| **Supporting Table 3.** Comparison of AlphaFold 3 predicted distances between $Cu^{2+}$ or $Zn^{2+}$ ions and potential coordinating or proximal residues in the IF1 tetramer modeled with four metal ions. | S2 |



### Supporting Figures



| | |
|---|---|
| **Supporting Figure 1.** Structural features of the IF1 dimer. | S3 |
| **Supporting Figure 2.** IF1 oligomerization is pH-dependent. | S4 |
| **Supporting Figure 3.** Representative far-UV CD spectra support metal-dependent stabilization of IF1 secondary structure. | S5 |
| **Supporting Figure 4.** Representative far-UV CD spectra show reversible thermal unfolding of IF1 under apo, $Zn^{2+}$, and $Cu^{2+}$-treated conditions. | S5 |
| **Supporting Figure 5.** Metal and pH-dependent differences in apparent van’t Hoff enthalpy during IF1 thermal unfolding. | S6 |
| **Supporting Figure 6.** High $Cu^{2+}$ concentrations cause irreversible unfolding at alkaline pH. | S6 |
| **Supporting Figure 7.** Effect of DSSO crosslinking efficiency on apparent IF1 trimer and monomer species. | S7 |
| **Supporting Figure 8.** IF1 SOFAST-HMQC spectra show pH-dependent changes across acidic to alkaline conditions. | S8 |
| **Supporting Figure 9.** $Cu^{2+}$ causes residue-dependent attenuation of IF1 SOFAST-HMQC resonances. | S9 |
| **Supporting Figure 10.** Representative absorbance spectra used for PAR competition experiments. | S10 |
| **Supporting Figure 11.** Predicted aligned error (PAE) by AlphaFold 3 of the IF1 tetramer with four $Zn^{2+}$ or $Cu^{2+}$ ions. | S11 |
| **Supporting Figure 12.** AlphaFold3 prediction of an additional metal-sensitive inter-dimer site. | S12 |

**Supporting Table 1. Comparison of $T_m$ values across IF1 constructs in the absence or presence of 10 µM $Zn^{2+}$ or $Cu^{2+}$ at pH 6.8** [a]

| IF1 variant | apo $T_m$ (°C) | $Zn^{2+}$ $T_m$ (°C) | $Cu^{2+}$ $T_m$ (°C) |
|---|---|---|---|
| **WT** | 55 | 73 | 80 |
| **H48A** | 56 | 65 | 62 |
| **H49A** | 51 | 56 | 62 |
| **E52A** | 54 | 67 | 60 |
| **H55A** | 53 | 67 | 81 |
| **H56A** | 56 | 61 | 60 |
| **E59A** | 45 | 55 | 71 |
| **E61A** | 48 | 65 | 88 |
| **E66A** | 47 | 56 | ND [b] |
| **E68A** | 46 | 63 | 79 |
| **H70A** | 50 | 59 | 54 |

[a] $T_m$ was calculated from CD-monitored thermal denaturation curves shown in Figure 4 fitted to Eq. 3.

[b] The $T_m$ was not determined as the unfolding transition did not progress sufficiently within the experimental temperature range to reliably estimate a midpoint.

**Supporting Table 2. Comparison of AlphaFold 3 prediction parameters and confidence scores for the IF1 tetramer modeled with four $Cu^{2+}$ or $Zn^{2+}$ ions.** [a]

| Parameter | $Cu^{2+}$ | $Zn^{2+}$ |
|---|---|---|
| pTM [b] | 0.738 ± 0.004 | 0.712 ± 0.004 |
| ipTM [b] | 0.728 ± 0.004 | 0.706 ± 0.009 |
| pLDDT [b] | 86.73 ± 0.37 | 84.49 ± 0.51 |
| Random seed | 998363175 | 405199547 |
| Number of models | 5 | 5 |
| Number of recycles | 10 | 10 |

[a] The mean ± SD was calculated from the five structural models generated from a single random seed for each metal.

[b] Predicted TM-score (pTM), interface predicted TM-score (ipTM), predicted local distance difference test (pLDDT).

**Supporting Table 3. Comparison of AlphaFold 3 predicted distances between $Cu^{2+}$ or $Zn^{2+}$ ions and potential coordinating or proximal residues in the IF1 tetramer modeled with four metal ions**

| Site [a] | Residue | $Cu^{2+}$ distance (Å) [b] | $Zn^{2+}$ distance (Å) [b] |
| --- | --- | --- | --- |
| i | H56 | 2.21 ± 0.39 | 2.12 ± 0.04 |
| i | H70 | 1.98 ± 0.02 | 1.98 ± 0.02 |
| i | E52 | 3.96 ± 0.04 | 3.89 ± 0.07 |
| i | E66 | 3.71 ± 1.35 | 3.15 ± 0.19 |
| ii | H48 | 2.31 ± 0.10 | 2.17 ± 0.08 |
| ii | H56 | 2.03 ± 0.02 | 2.10 ± 0.04 |
| ii | H70 | 2.08 ± 0.04 | 2.04 ± 0.01 |
| ii | E52 | 4.24 ± 0.14 | 4.20 ± 0.04 |
| ii | E66 | 4.51 ± 1.50 | 5.48 ± 1.16 |

[a] Sites (i) and (ii) correspond to the metal-binding environments identified in Figure 8.

[b] Distances were measured between the predicted metal-ion positions and the nearest imidazole nitrogen atoms of His residues or the carboxylate oxygen atoms of Glu residues. Values represent mean ± SD across five AlphaFold 3 structural predictions for each metal. Previously reported values for metal-imidazole nitrogen bond lengths in high-resolution protein structures are ~ 2.02 Å for Cu and ~ 2.04 Å for Zn (66). Longer $Cu^{2+}$-imidazole nitrogen distances (2.23 and 2.59 Å) have also been reported for presumed axial coordination (66).

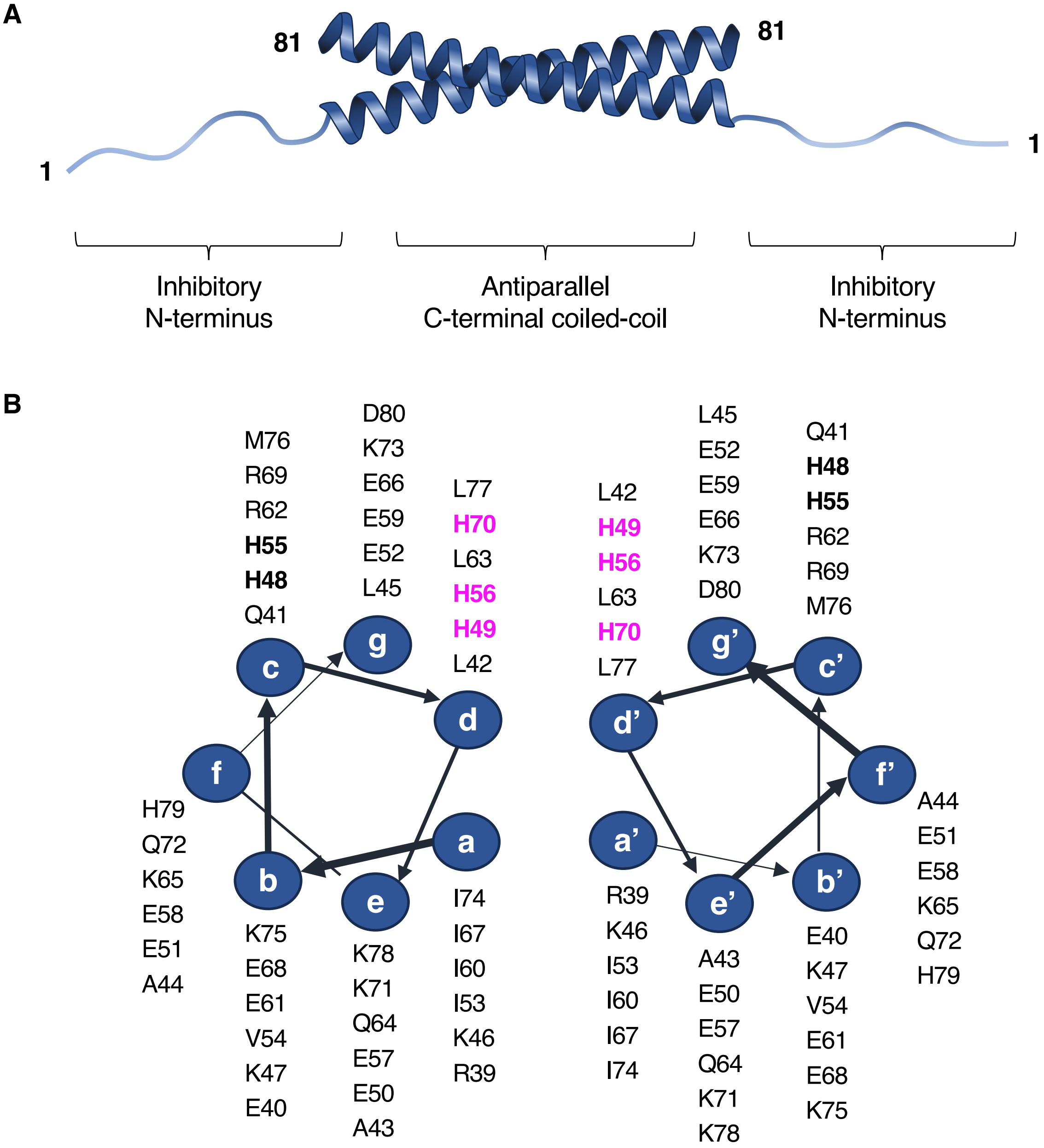


**Supporting Figure 1. Structural features of the IF1 dimer. (A)** Illustration of the IF1 dimer in which the C-termini (residues ~39-81) of two IF1 monomers form an antiparallel coiled-coil while the N-termini, constituting the inhibitory regions, remain disordered. **(B)** Helical wheel representation of the human IF1 antiparallel coiled-coil, in which the bolded residues indicate the conserved histidines whose protonation state has been implicated in pH-sensitive oligomerization. Three of these histidines (colored magenta) are at the **d** position of the heptad repeat, an unusual feature because interhelical **a** and **d** positions are usually occupied by hydrophobic residues. The residue numbering corresponds to the mature IF1 sequence. The heptad repeat assignments were obtained using Marcoil through the Waggawagga web server (12).

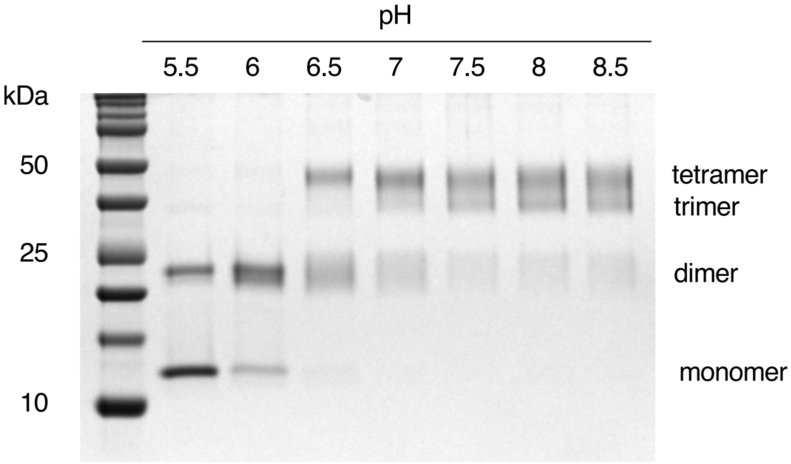


**Supporting Figure 2. IF1 oligomerization is pH-dependent.** Coomassie-stained Tris-tricine SDS-PAGE showing chemically crosslinked IF1 at the indicated pH values. IF1 was crosslinked with DSSO (100:1 molar ratio of DSSO to $IF1_{monomer}$) under reaction conditions at the indicated pH values. Crosslinking captures predominantly dimeric IF1 at pH 5.3, whereas higher oligomeric species are observed relative to dimer with increasing pH. Trimeric bands likely represent incompletely crosslinked tetramers (see Figure S7). Uncrosslinked IF1 migrates as a monomer and predominates at pH 5.3 and pH 6 where the DSSO crosslinking chemistry is suboptimal.

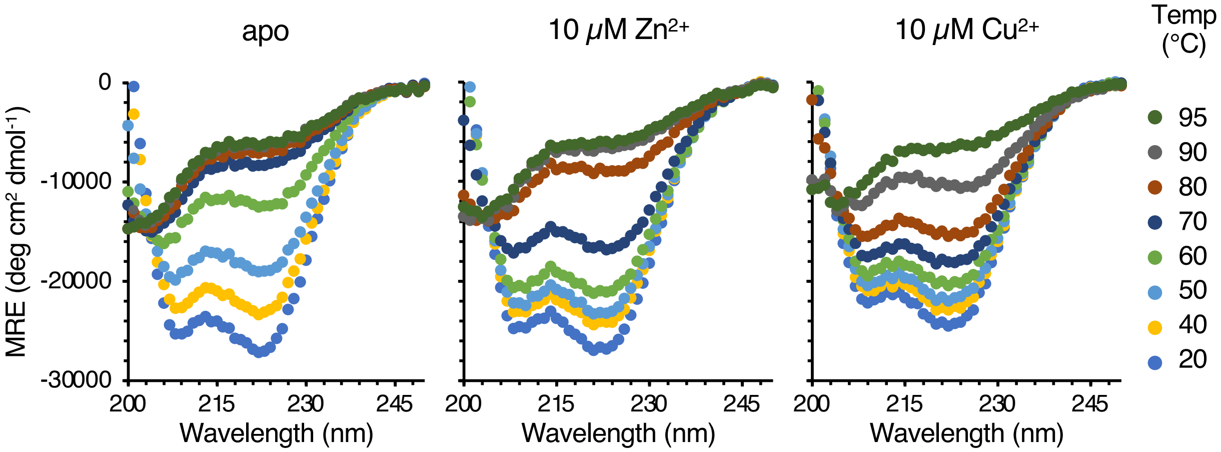


**Supporting Figure 3. Representative far-UV CD spectra support metal-dependent stabilization of IF1 secondary structure.** Far-UV CD spectra were collected during thermal denaturation of 5 µM IF1 monomer in 10 mM MOPS, pH 6.8, 50 mM NaCl, in the absence of metal or presence of 10 µM $ZnCl_2$ or 10 µM $CuCl_2$. Spectra were collected at the indicated temperatures and are plotted as mean residue ellipticity (MRE).

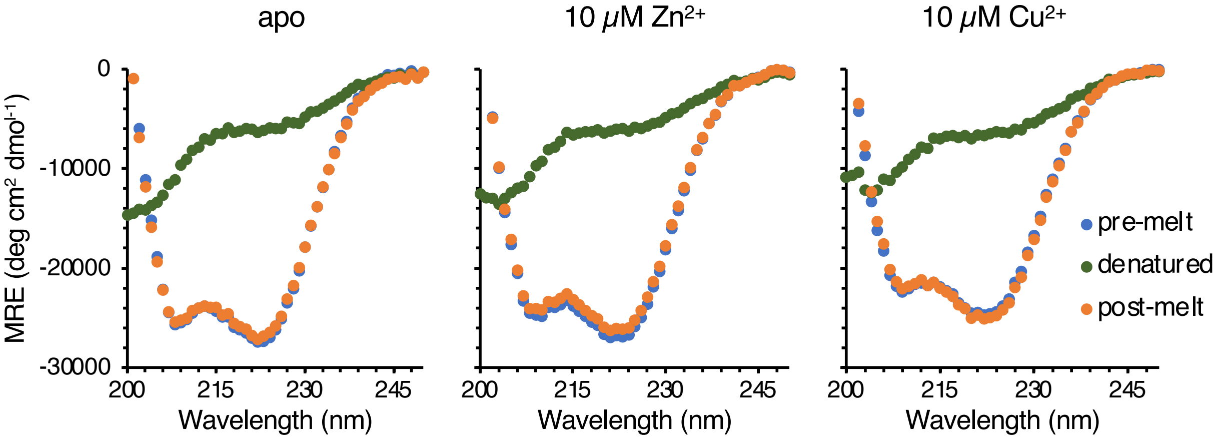


**Supporting Figure 4. Representative far-UV CD spectra show reversible thermal unfolding of IF1 under apo, $Zn^{2+}$, and $Cu^{2+}$-treated conditions.** Far-UV CD spectra of 5 µM IF1 monomer in 10 mM MOPS, pH 6.8, 50 mM NaCl were collected before heating, at elevated temperature, and after cooling in the absence of metal or in the presence of 10 µM $ZnCl_2$ or 10 µM $CuCl_2$. The overlap of pre- and post-melt spectra indicates recovery of IF1 secondary structure after thermal denaturation.

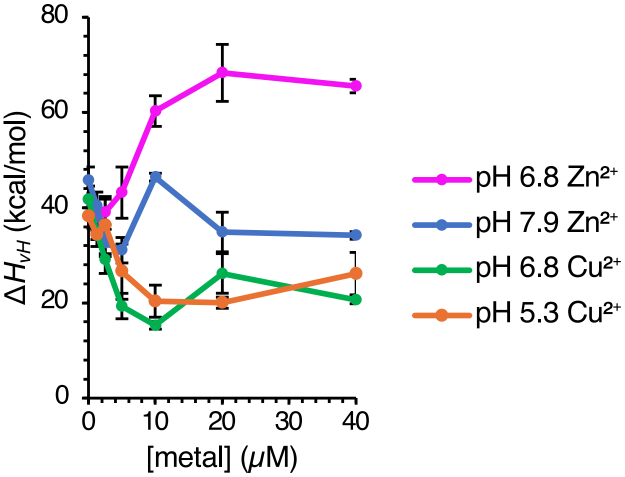


**Supporting Figure 5. Metal and pH-dependent differences in apparent van’t Hoff enthalpy during IF1 thermal unfolding.** Apparent van’t Hoff enthalpy values obtained from thermal denaturation fits are plotted as a function of metal concentration. Values represent mean ± SD from independent replicates (n=3). The $\Delta H_{vH,app}$ profiles are different depending on metal identity and pH, suggesting that $Zn^{2+}$ and $Cu^{2+}$ differently affect the apparent shape and cooperativity of IF1 thermal unfolding transitions. Because metal-dependent IF1 stabilization is coupled to changes in oligomeric state, the presented $\Delta H_{vH}$ values are interpreted as apparent descriptors of transition shape rather than true thermodynamic unfolding enthalpies.

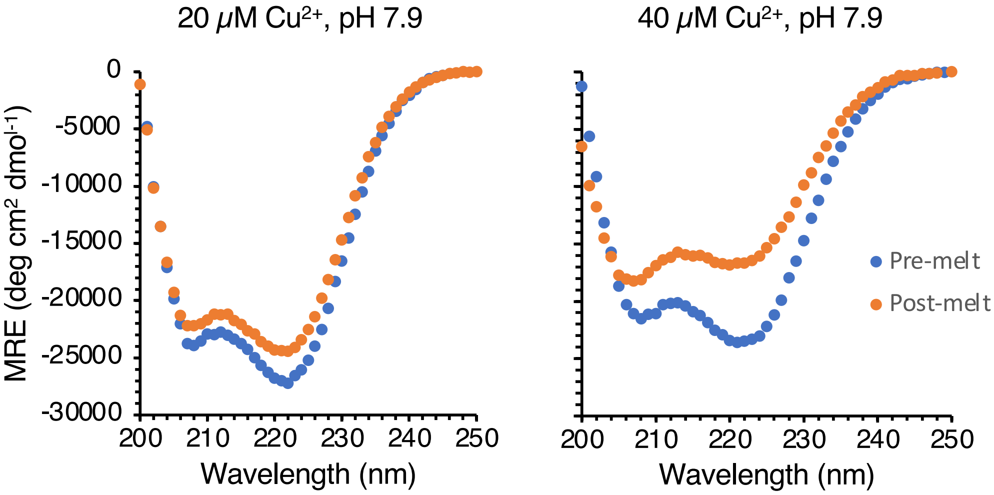


**Supporting Figure 6. High $Cu^{2+}$ concentrations cause irreversible unfolding at alkaline pH.** Far-UV CD spectra of 5 µM IF1 monomer in 10 mM MOPS, pH 7.9, 50 mM NaCl were collected before heating and after cooling in the presence of 20 and 40 µM $CuCl_2$. The non-overlapping pre- and post-melt spectra indicate incomplete recovery of IF1 secondary structure after thermal denaturation.

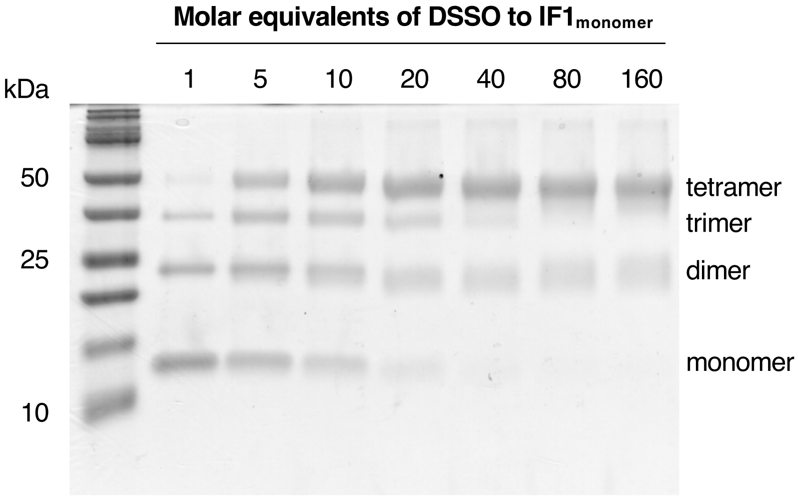


**Supporting Figure 7. Effect of DSSO crosslinking efficiency on apparent IF1 trimer and monomer species.** Coomassie-stained Tris-tricine SDS-PAGE showing crosslinked IF1 at the indicated DSSO:IF1 molar equivalents. IF1 was incubated with DSSO in 10 mM MOPS pH 7.9, containing 50 mM NaCl and the crosslinking reaction was carried out for 20 minutes at room temperature. Monomer bands correspond to protein that was not crosslinked and trimer bands likely represent incompletely-crosslinked tetramers.

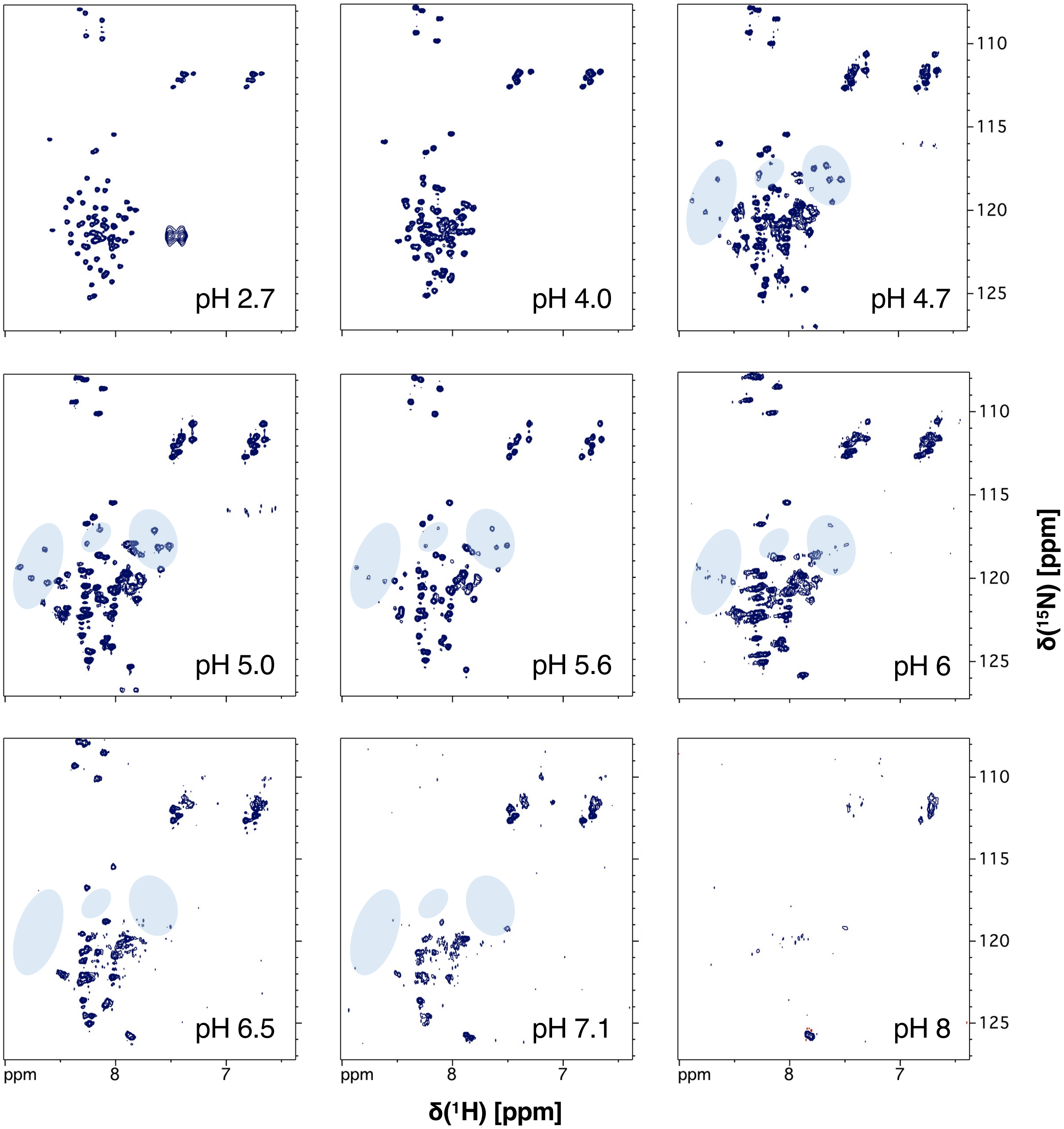



**Supporting Figure 8. IF1 SOFAST-HMQC spectra show pH-dependent changes across acidic to alkaline conditions.** Representative $^{1}H$-$^{15}N$ SOFAST-HMQC spectra of $^{15}N$-labeled IF1 collected across the indicated pH values (37°C). Spectra show pH-dependent changes in resonance intensity and peak distribution, with substantial resonance attenuation at neutral-to-alkaline pH. Particularly sensitive to pH are resonances from the coiled-coil, highlighted in light blue. At pH 2.7 and 4.0, IF1 is acid-denatured and unfolded. These spectral changes are consistent with increased conformational exchange and/or changes in IF1 oligomeric state as pH increases. Above pH 7.5 crosspeaks are probably lost due to fast hydrogen exchange from the unstructured N-terminus (49).

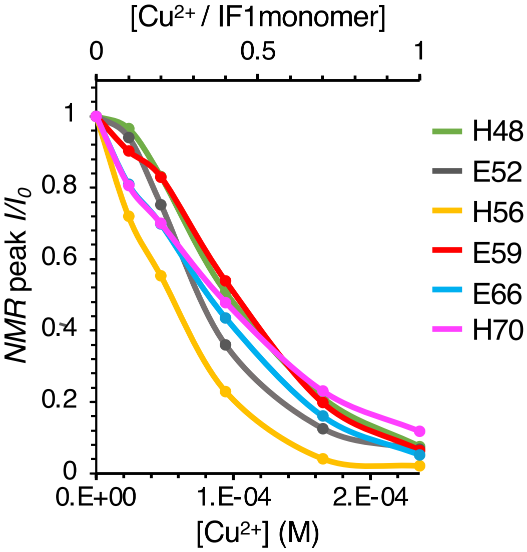


**Supporting Figure 9. $Cu^{2+}$ causes residue-dependent attenuation of IF1 SOFAST-HMQC resonances.** Normalized SOFAST-HMQC peak intensities, $I/I_0$, from the $Cu^{2+}$ titration were plotted as a function of increasing $CuCl_2$ concentration. Experiments were performed at pH 5.3 with 260 µM $IF1_{monomer}$. Individual traces are shown for H48, E52, H56, E59, E66, and H70, with $Cu^{2+}$ concentration (M) on the primary x-axis and molar equivalents relative to $IF1_{monomer}$ on the secondary x-axis. Because $Cu^{2+}$ is paramagnetic, resonance attenuation includes contributions from paramagnetic relaxation as well as metal occupancy, so these data were not used to determine binding affinity or stoichiometry.

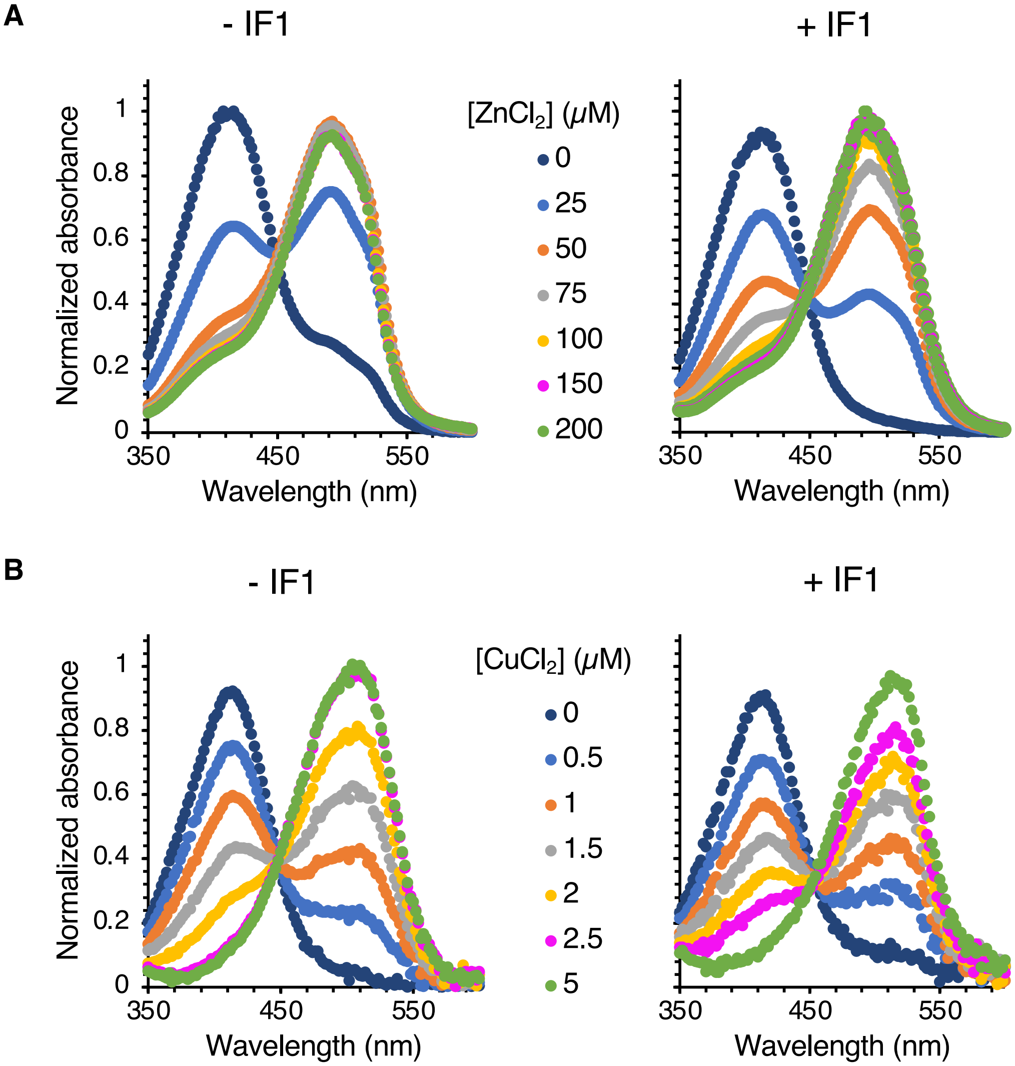


**Supporting Figure 10. Representative absorbance spectra used for PAR competition experiments.** Free PAR absorbs strongly in the 410-415 range, and this is shifted to 490-520 nm when PAR is bound to metal. **(A)** Comparison of $ZnCl_2$ titrated in a solution containing 100 μM PAR, in the absence (left) or presence (right) of 100 μM $IF1_{monomer}$. **(B)** Comparison of $CuCl_2$ titrated in a solution containing 2.5 μM PAR in the absence (left) or presence (right) of 20 μM $IF1_{monomer}$. A single isosbestic point is observed across all metal titrations, which is consistent with a two-state equilibrium between free PAR and metal-bound PAR without complicating intermediates.

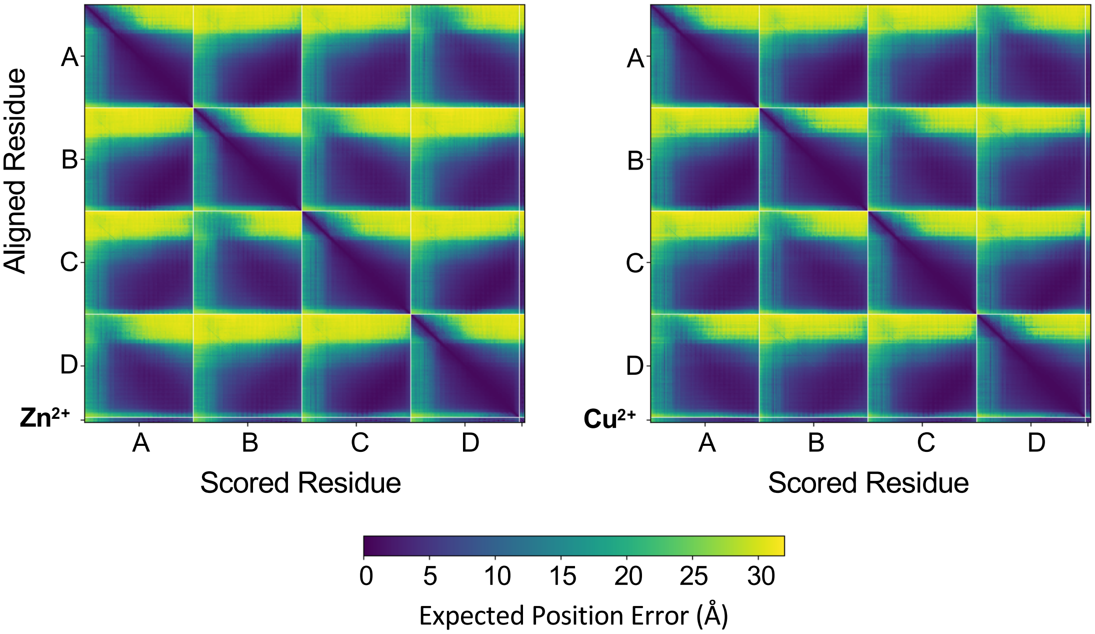


**Supporting Figure 11. Predicted aligned error (PAE) by AlphaFold 3 of the IF1 tetramer with four $Zn^{2+}$ (left) or $Cu^{2}+$ (right) ions.** We generated both heat maps from the highest-ranking AF3 model for each metal. The letters A-D represent each of the four chains forming the IF1 tetramer. Each chain comprises 81 residues, arranged sequentially from left to right on the x-axis and from top to bottom on the y-axis. The darker blue regions indicate high confidence in relative positioning, with green/yellow indicating greater uncertainty. The diagonal blocks reflect the confidence within each chain, while the off-diagonal blocks report on the confidence in the relative positioning across different IF1 chains. ChatGPT (OpenAI) was used to process the exported PAE matrices and generate the corresponding heatmaps.

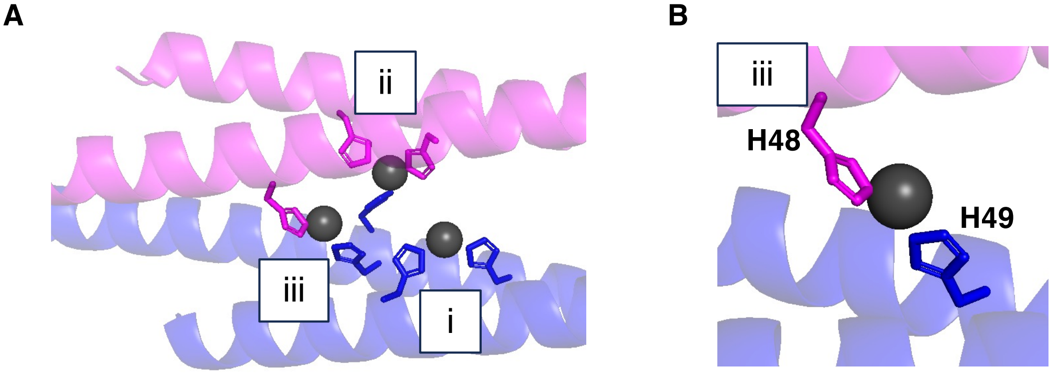


**Supporting Figure 12. AlphaFold3 prediction of an additional metal-sensitive inter-dimer site. (A)** Expanded view of the AF3-predicted IF1 tetramer interface generated with six metal ions and four IF1 chains. The two IF1 dimers are colored blue and magenta, histidine residues are shown as sticks, and modeled metal ions are shown as gray spheres. Numbered boxes indicate the three predicted metal-sensitive environments. **(B)** Close-up view of site (iii), in which H48 from one dimer is positioned near H49 from the opposing dimer. This site forms a third candidate metal-sensitive bridge across the two dimers.
